# Red snow metagenome and metatranscriptomes reveal evolutionary history and cyst functional repertoire of *Sanguina nivaloides*

**DOI:** 10.64898/2026.12.23.776335

**Authors:** Pierre Guenzi-Tiberi, Jade A. Ezzedine, Gaelle Villain, Robin Kodner, Léon Roussel, Breanna B. Raymond, Alberto Amato, Lynne Quarmby, Eric Maréchal, Eric Coissac

## Abstract

The green alga *Sanguina nivaloides* dominates red snow in polar and alpine regions as cysts. These cysts are photosynthetically active and sensitive to freezing, but the genes supporting their physiology have not been described. From alpine blooms, we reconstructed a draft metagenome-assembled genome and a consensus cyst metatranscriptome shared by four blooms. A 181-gene phylogeny places *Sanguina* in one of four distinct lineages containing snow algae, which diverged in close succession. Under the retained clock model, their earliest divergences fall within the Cryogenian, suggesting an association with global glaciations; ages remain model-dependent. Protein composition and gene structure show no apparent signature shared by cold-adapted species. The 5,003 consensus proteins show that walled, immotile cysts express genes covering photosynthesis, central carbon metabolism, lipid synthesis, triacylglycerol storage and astaxanthin synthesis. They include genes of photosystem II repair, four routes of energy dissipation, the synthesis of two phosphorus-free membrane lipids, and a single carotenoid ketolase predicted in the endoplasmic reticulum. Regarding low temperature, cysts express fatty acid desaturases and pathways to compatible solutes, whereas no known ice-binding protein is detected. These data support a model in which persistence in melting snow relies on photoprotection, carbon management, phosphorus economy and tolerance to low temperature.

## Introduction

Red snow is caused by blooms of green microalgae that develop on melting snowfields in alpine and polar regions [1,2]. In these blooms, algae are found as cysts, which are walled and immotile cells [1,3]. Their red colour is due to secondary carotenoids such as astaxanthin, which accumulate in the cells and dominate over chlorophylls [4]. Cysts populate the liquid water that circulates between ice grains, an oligotrophic environment where light is scattered in all directions [5], and they are exposed to temperatures close to 0 °C and to freeze–thaw cycles. The mechanisms that allow snow algae to live in this habitat are not well understood.

Red snow blooms can arise from phylogenetically distinct genera of Chlorophyceae, including *Sanguina*, *Chloromonas*, *Chlainomonas* and *Rosetta*, which were described with molecular approaches [1,6–8]. Among them, *Sanguina nivaloides* is the dominant species of red snow in polar and alpine regions of both hemispheres [1,2], whereas the second species of the genus, *S. aurantia*, is found in orange blooms. Marker genes place *Sanguina* close to psychrophilic strains assigned to cf. *Sphaerocystis* [1]. This placement relies however on a small number of marker genes, and the time at which the lineages that include snow algae diverged is not known.

In algae that live in sea ice, in ice-covered lakes or on glaciers, several genomic features have been associated with life at low temperature. The best documented is the presence of ice-binding proteins, which were described in several lineages of algae associated with ice or snow, often in multiple copies and after acquisition by horizontal gene transfer [9–11]. Larger genomes and a higher number of duplicated genes were also reported in cold-adapted Chlamydomonadales [12,13], as well as convergent amino acid substitutions in psychrophilic green algae [14]. Whether the algae of red snow share these features is an open question, since genome sequences are rare and are in most cases restricted to strains that can be cultured [12,13,15]. For *S. nivaloides*, sequence data beyond a few marker genes are limited to gene fragments obtained from pools of cysts sorted by morphology [16].

In the field, *S. nivaloides* is observed as red cysts. The motile vegetative stage of *S. aurantia* was isolated and can be grown in culture [17], which allowed the sequencing of its genome [13]. A strain of *S. nivaloides* isolated from red snow in Norway was also reported in culture, as green motile cells with two flagella [18]. The formation of cysts from these cultures has not been reported, and our attempts to grow *S. nivaloides* from alpine blooms have not been successful. The cyst, which is the stage found in blooms, can be studied only in natural samples. Cysts collected in the field were previously analysed by imaging, lipidomics, ionomics and measurements of photosynthesis [5]. These analyses showed that cysts are photosynthetically active and sensitive to freezing, that their lipids have the signature of a phosphorus limitation, and that they store triacylglycerol and astaxanthin in large cytosolic lipid droplets. The cyst appears therefore as an active cell rather than a dormant stage, but the genes that support this physiology have not been described.

Here, we combine a draft metagenome-assembled genome (MAG) of *S. nivaloides* and metatranscriptomes from four independent red snow blooms of the French Alps to address three questions: (i) the position and the age of the *Sanguina* lineage, based on genome-scale data, (ii) the presence in *Sanguina* of the genomic features described in other ice-associated algae, and (iii) the genes expressed by cysts in their natural habitat. We show that *Sanguina* belongs to one of four distinct lineages that include snow algae; under the clock model retained, the earliest divergences of these lineages fall within the Cryogenian, although ages depend on the model. Neither the composition of proteins nor the structure of genes shows a signature shared by cold-adapted species. The transcripts shared by the four blooms show that the cyst, although it is a walled and immotile cell, expresses the functions of an active cell. Together with the physiology of cysts described earlier, these results support a model in which the persistence of cysts in melting snow relies on photoprotection, carbon management, phosphorus economy and tolerance to low temperature.

## Results and Discussion

### Natural blooms provide a draft genome assembly of *Sanguina nivaloides* and a consensus metatranscriptome of its cysts

Since our samples are cysts collected in natural blooms, in which the alga is mixed with other organisms, the genome of *S. nivaloides* was reconstructed from metagenomic data. RNA was extracted from four blooms, SN_01 to SN_04, collected at distinct alpine sites in 2023 and 2024. DNA was extracted from one of these blooms, SN_02 (Col des Rochilles), for long-read sequencing, and from a fifth bloom, collected in 2021 at Vallon Roche Noire, the site of SN_01, for short-read sequencing (Supplementary Table 1; Supplementary Fig. 1). Because the amount of DNA of the alga was limited, the long and short reads were assembled together, and the contigs of *S. nivaloides* were then selected among the eukaryotic sequences by binning and by comparison with the transcripts of the alga. The resulting MAG comprises 21,262 contigs for a total of 135.7 Mb, with an N50 of 6.8 kb and 23,109 predicted gene models (Supplementary Table 2). Its attribution to *S. nivaloides* is supported by the reconstructed 18S rRNA gene (99.94% identity; LC648245) and by the internal transcribed spacer 2 (ITS2; 100% identity; MK728591), which distinguishes *S. nivaloides* from *S. aurantia*. To our knowledge, this is the first genome assembly of this species. It recovers 44.5% of the conserved single-copy genes searched by BUSCO as complete and 10.9% as fragmented. About half of these gene models are incomplete (see Methods), so that their number is higher than the number of gene loci. The groups of contigs (bins) retained for the MAG are described in Supplementary Fig. 2 and Supplementary Table 3.

From the RNA, we derived two sets of transcripts for each site (Supplementary Fig. 1). The larger sets, which are enriched in Chlorophyta sequences, contain 16,252 to 18,449 transcripts with a BUSCO completeness of 60.5 to 78.2%, and we used them for the phylogenomic analyses. The second sets are consensus sets: they retain only the transcripts that are detected at the four sites and that show a consistent sequencing depth in the metagenomic data, a criterion used to verify that they originate from the same species (Supplementary Figs. 3–5). They contain 4,983 to 5,028 transcripts per site, with a BUSCO completeness of 49.9 to 55.9%. The consensus set of site SN_01, with 5,003 predicted proteins corresponding to 4,962 loci, is used below as the reference set of genes expressed by cysts.

The MAG supports the identification of the species and the comparison of gene structure (Supplementary Figs. 6–11), whereas its completeness does not allow genome-wide analyses of gene content, such as gene duplication or genome expansion, as conducted in other ice-associated algae [19]. Our study of cysts was performed on a rigorous set, restricted to the transcripts detected in four independent blooms, which is therefore reliable for the presence of genes. Conversely, a gene that is absent from this set may be present in the genome: in a control with ribosomal proteins, 44 of 53 reference proteins were recovered (see Methods). Such genes are reported below as “not detected”.

### The lineage of *Sanguina* and three other distinct lineages that include snow algae diverged in close succession, in the Cryogenian and the Ediacaran under the Cox–Ingersoll–Ross (CIR) clock model

We inferred the position of *S. nivaloides* from 181 single-copy orthologous genes in 148 genomes and transcriptomes (Supplementary Table 4). For *S. nivaloides*, these genes were recovered from the transcripts of the four blooms, and the snow algae of the dataset are those for which genome-scale data were available. Three reconstructions were compared: a coalescent-based method, in which the species tree is built from the trees of individual genes, and two methods based on the concatenation of the gene alignments, with either a single substitution model or gene-partitioned models (Fig. 1; Supplementary Figs. 12–13; Supplementary Table 5). The three trees are congruent at the class and order levels and agree with previous studies [1,20]. The four *S. nivaloides* datasets group together and form a clade with the two *S. aurantia* isolates. Among the taxa with genome-scale data, the closest relative of the genus is the psychrophilic strain *Sphaerocystis* sp. CCCryo 101-99. This placement confirms, with 181 nuclear genes, the phylogenies based on the 18S rRNA gene and on the chloroplast *rbcL* marker [1]. The sister group of the *Sphaerocystis*–*Sanguina* clade depends on the method and has a low support (Supplementary Note 1).

**Fig. 1.**
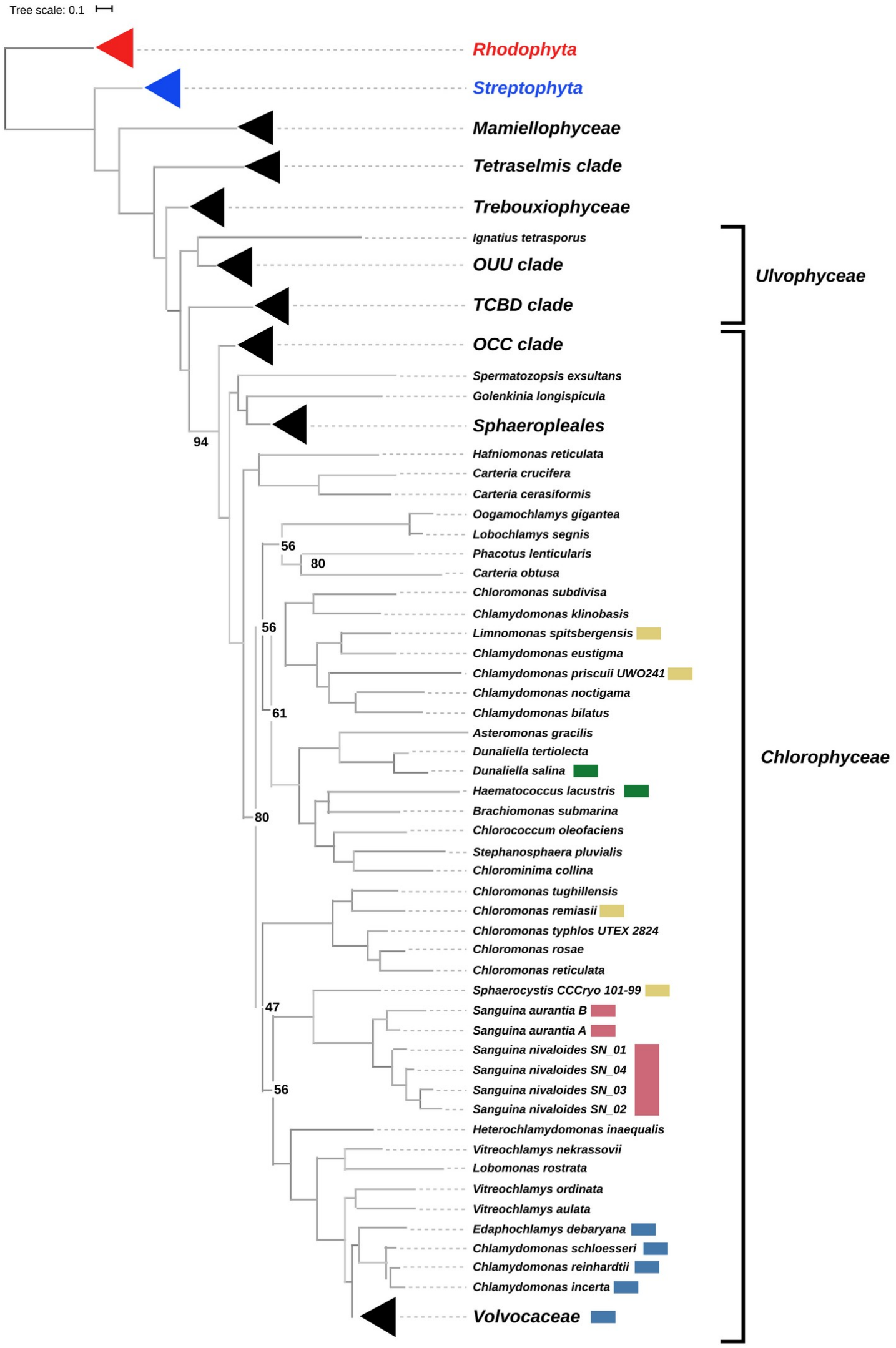
Phylogenomic analysis placing *Sanguina* within the Chlorophyceae. The phylogenomic analysis is based on 181 concatenated single-copy genes and was performed using IQ-TREE under a maximum likelihood framework. Coloured rectangles indicate the algal groups compared in amino acid composition and genomic feature analyses: blue, mesophilic algae; pink, *Sanguina* species; yellow, psychrotolerant algae; green, algae resistant to oxidative stress. Only ultra-fast bootstrap values below 95 are shown. Scale bar, 0.1 substitutions per site.

The other snow algae of the dataset belong to three other parts of the tree. The snow-associated *Chloromonas* species form a group in the three reconstructions, and their position relative to the *Sphaerocystis*–*Sanguina* clade depends on the method (Supplementary Note 1). *Limnomonas spitsbergensis* and *Chlorominima collina*, both reported from snow, are placed elsewhere: the former with psychrophilic *Chlamydomonas* species, and the latter with *Stephanosphaera pluvialis*, in a clade that also includes *Haematococcus lacustris*, also named *H. pluvialis* [21]. The analysis of 181 genes confirms therefore that the species living in snow do not form a single clade and belong to distinct lineages of the Chlorophyceae, as shown with single marker genes. Some internal nodes of this part of the tree have a low support and are associated with short internal branches (Supplementary Table 6; Supplementary Note 1), a pattern that is expected when divergences are too close in time for individual genes to accumulate a phylogenetic signal.

**Fig. 2.**
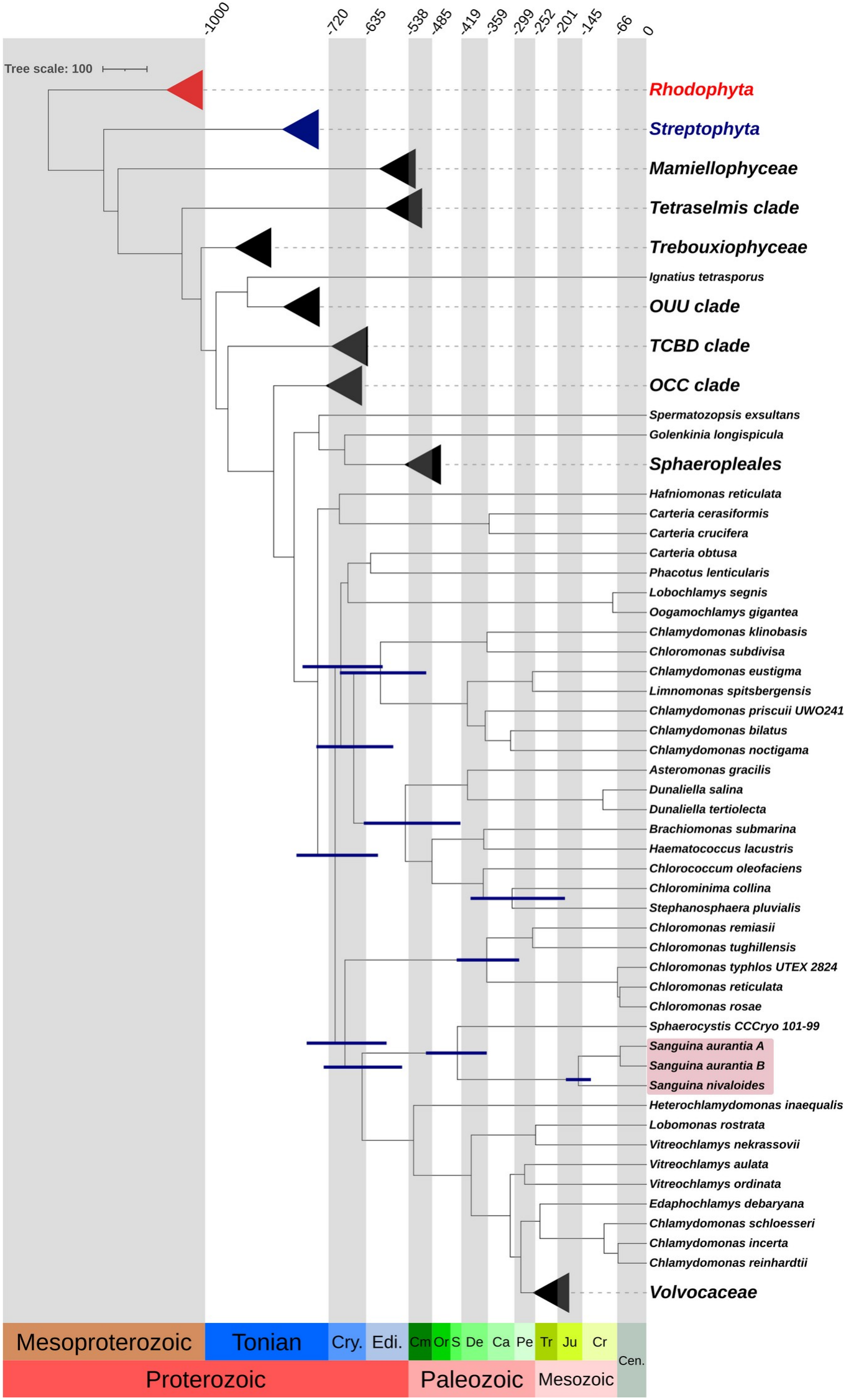
Time-calibrated phylogeny of the Archaeplastida under the CIR clock model, with the position of *Sanguina* and other snow algae. The topology is that of the maximum-likelihood tree inferred from the concatenated alignment of 181 nuclear genes, and the support values are those of Fig. 1. The analysis included the four *S. nivaloides* datasets, and only SN_01 is shown. The three *Sanguina* datasets are highlighted in pink. Divergence times were estimated under the CIR relaxed clock model with the 16 most clock-like genes selected with SortaDate and 12 fossil calibrations. Blue bars show the 95% highest posterior density interval of the nodes located on the lineages that lead to snow algae. The ages obtained with the four other clock models are given in Supplementary Table 8. The scale at the top is in million years before present (Ma). Grey vertical bands mark the Mesoproterozoic, the Cryogenian, the Cambrian, the Devonian, the Permian, the Jurassic and the Cenozoic. Geological time is shown at the bottom. Upper row, from left to right: Mesoproterozoic; Tonian; Cry., Cryogenian; Edi., Ediacaran; Cm, Cambrian; Or, Ordovician; S, Silurian; De, Devonian; Ca, Carboniferous; Pe, Permian; Tr, Triassic; Ju, Jurassic; Cr, Cretaceous. Lower row: Proterozoic, Paleozoic and Mesozoic. Cen., Cenozoic. Clade names are abbreviated as in Fig. 1.

We then estimated divergence times with the 16 genes whose evolution is the closest to a molecular clock and with 12 fossil calibrations distributed across the Archaeplastida, all of them outside the Chlorophyceae. Five clock models were compared (Fig. 2; Supplementary Tables 7 and 8). The ages depend on the clock model. For a given node, the difference between the highest and the lowest of the five mean ages, divided by their median, has a median value of 66% over the 147 nodes. This value is 39% when the log-normal model, whose two chains have not converged for the age of the root, is excluded (Supplementary Table 9; see Methods). For Fig. 2, we retained the CIR model, one of the two autocorrelated models [22], and the ages of nine main nodes under the five models are given in Supplementary Table 8. This choice is coherent with a control in which the maximum-likelihood tree of the 181 genes was dated with a least-squares method under a strict clock: the CIR model is the only one whose ages are within the 95% intervals of this control for these nine nodes. Since the control shares sequence data and calibrations with the Bayesian analysis, it is a test of coherence and not an independent confirmation (Supplementary Note 1).

Four lineages include species reported from snow: those of *Sanguina*, of the snow-associated *Chloromonas* species, of *C. collina* and of *L. spitsbergensis*. Under each of the five clock models, these lineages diverge from the other Chlamydomonadales in close succession: between the mean ages of the first and of the last of the four divergences, the time elapsed is 86 to 144 million years, depending on the model (Supplementary Table 8). The uncertainty on this duration was not estimated. The close succession of these mean ages is coherent with the short internal branches. In contrast, the dates of these divergences depend on the model. They are placed between 686 and 547 million years ago (Ma) under the CIR model, in the Cryogenian and the Ediacaran. They are placed at earlier or later dates under the other models, for instance between 792 and 648 Ma under the log-normal model and between 516 and 382 Ma under the uncorrelated gamma model (Supplementary Table 8; Supplementary Note 1; geological periods are shown in Fig. 2). Under the CIR model, *Sanguina* diverges from *Sphaerocystis* 428 Ma ago (95% interval, 358–500 Ma), and *S. nivaloides* from *S. aurantia* 154 Ma ago (126–182 Ma).

The lineages that include snow algae are therefore ancient: under all models, the mean ages of their divergences are older than 380 Ma, and the lower bounds of the 95% intervals are older than 265 Ma (Supplementary Table 8). After such a long time, the mechanisms that allow life in snow may be ancient and shared, or may have been recruited, regulated or combined differently in each lineage. Whether these mechanisms were inherited from a common ancestor or acquired independently cannot be deduced from these ages, and requires the history of the gene families concerned.

This chronology supports the hypothesis of a diversification of these lineages at the time of the Cryogenian glaciations, known as Snowball Earth. The CIR model, which is the only one whose ages are coherent with the control based on the 181 genes, places the first two divergences in the Cryogenian, at the time of the Sturtian and Marinoan glaciations, which occurred between 717 and 635 Ma [23,24], and the two following ones in the Ediacaran. The control places the four divergences at the end of the Cryogenian and in the Ediacaran. The log-normal model, which is also autocorrelated, places them earlier, in the Tonian and the Cryogenian; since the two chains of this model have not converged for the age of the root, we do not use its ages in support of the hypothesis. The presence of snow algae during the Cryogenian was also discussed on the basis of the resemblance between cysts of modern snow algae and spheroidal microfossils, a resemblance that is not sufficient to establish the affinity of these fossils [25]. This hypothesis has two limits. First, the two uncorrelated models and the strict clock place these divergences later, between the Ediacaran and the Devonian. Second, the date at which two lineages diverge is not the date at which life on snow was acquired: in the glacier alga *Ancylonema nordenskiöldii*, the adaptation to ice was found to be specific to the lineage, which diverged from its closest relative between 520 and 455 Ma, after the Cryogenian [19]. A diversification of the lineages of snow algae at the time of the Cryogenian glaciations is therefore a hypothesis supported by the CIR model, which depends on the choice of this model. It can be tested by the dating of other lineages associated with snow or ice and by the history of the gene families concerned.

### The composition of proteins and the structure of genes show no signature shared by cold-adapted species

Since snow algae belong to distinct and ancient lineages, we asked whether cold-adapted species share features at the scale of the genome. Features of this kind were proposed to be associated with adaptation to cold, such as convergent amino acid substitutions [14] or a higher number of duplicated genes [12]. We examined two features in *Sanguina*: the amino acid composition of proteins and the structure of genes. Amino acid frequencies were compared in four groups of Chlorophyceae with available genomes (see Methods): eleven mesophilic species, two species resistant to oxidative stress, four psychrotolerant species and three *Sanguina* datasets (Supplementary Tables 10–11). The comparison was made for complete protein sets and for the proteins homologous to those of the *S. nivaloides* reference set (Supplementary Fig. 14).

In the homologous set, *Sanguina* differs from mesophilic species for ten residues (Supplementary Fig. 14b; Supplementary Table 12). These differences cannot be attributed directly to temperature, since the nucleotide composition of a genome influences the amino acid composition of its proteins [26]. The content of coding sequences in guanine and cytosine (GC content) is correlated with the first axis of variation of amino acid composition (r = 0.93; Supplementary Fig. 15), and *S. nivaloides* has the lowest value (56%; Supplementary Fig. 6). Once GC content is taken into account, the three *Sanguina* datasets keep a distinct composition for seven residues. However, none of these residues departs from the value expected from GC content in *Chlamydomonas priscuii*, a psychrophilic alga from Antarctica, and the excess of two of them, histidine and glutamine, is also found in *Dunaliella salina*, a species that is not associated with cold habitats (Supplementary Note 2). *Sanguina* proteins have therefore a distinct composition, but we find no signature that is specific to cold-adapted Chlorophyceae. Since the three *Sanguina* datasets come from two closely related species, this composition is better described as a character of the lineage.

The structure of genes leads to the same conclusion. Across the Chlorophyceae with available genomes, GC content at the third codon position and exon length show no relation with the psychrotolerant character of species (Supplementary Figs. 6–7). Intron length follows a bimodal distribution in *Sanguina* and in *Chloromonas remiasii* (Supplementary Figs. 8–11). Since the evolution of introns depends on general population-genetic processes [27], we do not attribute this feature to life in snow. Genome expansion and gene duplication cannot be evaluated with the MAG of *S. nivaloides*; in *S. aurantia*, the genome is smaller than those of three other cold-adapted Chlamydomonadales, with fewer duplicated genes than in two of them [13]. Adaptations to cold may exist at the level of individual proteins, which these global comparisons do not address. In addition, this comparison relies on four psychrotolerant species and two *Sanguina* species, and should be repeated when more genomes of snow algae and of psychrophilic green algae are available.

### The genes expressed by cysts cover the metabolism of an active cell

The comparison of genomes does not indicate which functions are used in snow. We then examined the genes expressed by cysts in natural blooms, since the formation of cysts has not been reported in culture. The 5,003 proteins of the reference set, which are encoded by transcripts detected in four independent blooms, describe the metabolism of an active cell in its main components. We assigned 1,664 of these proteins to 21 functional categories by combining similarity searches, the predictions of FANTASIA, a tool based on protein language models [28], and manual examination (Supplementary Data 1). They cover the nuclear-encoded components of all photosynthetic complexes, central carbon metabolism, and the synthesis of carotenoids, from their isoprenoid precursors to astaxanthin. Acyl-lipid metabolism was analysed separately, with a curated framework of 274 reactions, established for *Arabidopsis thaliana* and completed with the characterised enzymes of *Chlamydomonas reinhardtii*, and candidates were identified by reciprocal sequence searches in the reference set and in two genome assemblies of *S. aurantia* (Supplementary Data 2). Of the 239 reactions for which a reference gene is known, 125 are associated with a candidate; for seven of these candidates, the precise function is not resolved within the protein family. This coverage is obtained although the reference set is restricted to transcripts shared by the four sites and the framework was first established for a land plant. When the comparison is made with *C. reinhardtii*, the candidates cover 62 of the 74 reactions for which a reference protein of this alga is available, from fatty acid synthesis in the plastid to triacylglycerol storage in lipid droplets. In contrast, none of the nine reactions that are absent from the genome of *C. reinhardtii* has a candidate in *S. nivaloides*. Functions that are classically associated with vegetative cells in other algae are therefore expressed at the cyst stage in natural blooms.

These data describe the expression of genes: enzyme activities, metabolite levels and protein locations were not measured here, and the locations given below are predictions (see Methods). Since all samples correspond to the cyst stage, we describe the genes expressed at this stage, without reference to genes induced or repressed during the formation of cysts. To identify the functions that are over- or underrepresented among the genes expressed by cysts, we compared the reference set with the complete proteome of *S. aurantia* by Gene Ontology (GO) enrichment. Overrepresented terms concern non-photochemical quenching, responses to high light and oxidative stress, Rubisco assembly, lipid biosynthesis, vesicle-mediated transport and ribosomal components (Supplementary Fig. 16), whereas underrepresented terms concern the regulation of transcription, cilia and motility (Supplementary Fig. 17). Table 1 summarises the functions expressed in cysts, and the identifiers of the genes discussed below, which start with SN_01, are listed in Supplementary Table 13.

**Table 1.** Functions expressed by *S. nivaloides* cysts at four bloom sites. Counts are numbers of transcripts of the reference set (Supplementary Data 1 and 2). PSII, photosystem II; TAG, triacylglycerol; PG, phosphatidylglycerol; PE, phosphatidylethanolamine; PC, phosphatidylcholine; ER, endoplasmic reticulum.

| **Function** | **Expressed in cysts** | **Not detected** |
|---|---|---|
| Cell wall, motility and light sensing | 30 transcripts of cell-wall metabolism; 23 transcripts in the flagella and motility category, including a reduced centriolar module of 3 transcripts; 2 proteins with a LOV domain |  |
| Photosynthesis and repair of photosystem II | 120 transcripts of photosynthesis and light harvesting; repair cycle of PSII: proteases FtsH1, FtsH2 and Deg1, assembly factor HCF136, D1 processing peptidase and 2 low-PSII-accumulation proteins | EPYC1, the protein that links Rubisco in the pyrenoid of *C. reinhardtii* |
| Dissipation of excess light energy | Non-photochemical quenching: LHCSR candidate and 2 PsbS-type proteins; electron transfer to oxygen: plastid terminal oxidase, flavodiiron proteins FLVA and FLVB, and mitochondrial alternative oxidase |  |
| Removal of reactive oxygen species | 3 superoxide dismutases, 5 glutathione peroxidases, 4 class I heme peroxidases and 1 related protein of the TL29 type, 2 glutathione reductases, 1 catalase; γ-glutamylcysteine synthetase | Glutathione synthetase (present in *S. aurantia*) |
| Carbon storage | Starch phosphorylation, degradation and synthesis; assembly of TAG: 2 glycerol-3-phosphate acyltransferases, 1 lysophosphatidic acid acyltransferase, 3 diacylglycerol acyltransferases (DGAT) and 1 phospholipid:diacylglycerol acyltransferase; proteins of lipid droplets: major lipid droplet protein, seipin and caleosin; TAG lipase of the SDP1 type; peroxisomal fatty acid catabolism | Maltose transporter of the MEX1 type |
| Phosphorus economy | 7 phosphate-transport transcripts; complete pathway to the sulfolipid; betaine-lipid synthase; extraplastidial pathway to PG | Phosphatidylglycerophosphate synthase predicted in the plastid (two genes in *S. aurantia*); Kennedy pathway to PE (kinase and cytidylyltransferase present in *S. aurantia*); phosphatidylserine synthase; pathway to PC |
| Nitrogen and sulfur supply | 14 transcripts of nitrogen uptake and assimilation; 24 transcripts of sulfur assimilation and metabolism; 161 membrane transporters |  |
| Carotenoids and astaxanthin | 50 carotenoid transcripts; single β-carotene ketolase predicted in the ER; 9 fibrillins; 5 carotenoid-degrading enzymes; 1 type 1 DGAT and 2 acyltransferases of the esterase/lipase/thioesterase family, candidates for astaxanthin esterification | Second β-carotene hydroxylase; carotenoid transporter (none characterised in green algae) |
| Low temperature and freezing | Fatty acid desaturases: plastid acyl-ACP, ω3, FAD2-type and FAD5-type desaturases, and 3 desaturases fused to a cytochrome b5 domain; pathways to the compatible solutes trehalose, raffinose, *myo*-inositol, glycerol and spermidine; a late embryogenesis abundant protein | Ice-binding proteins of the known classes; pathways to glycine betaine, dimethylsulfoniopropionate, ectoine, taurine, mannitol and sorbitol |

#### Cysts express genes of cell-wall metabolism and a small set of flagellar genes

The cyst is surrounded by a smooth wall, 66 to 154 nm thick [5], and thirty transcripts of cell-wall metabolism are expressed, together with components of vesicular trafficking. Although cysts are immotile, twenty-three transcripts are assigned to flagella and motility; their detection does not indicate that a flagellum is assembled (Supplementary Note 3).

#### Cysts express the genes of the photosynthetic apparatus, of the repair of photosystem II and of four routes of energy dissipation

In the snowpack, light is scattered by ice grains, so that cysts receive light from all directions [5]. Cysts are photosynthetically active in these conditions: non-photochemical quenching, a mechanism of energy dissipation [29], is induced at 337 µmol photons m^−2^ s^−1^, and photochemical efficiency persists after one year at 4 °C [5]. We examined which components of photosynthesis are expressed. The photosynthesis category contains 120 transcripts, which correspond to nuclear-encoded components of the two photosystems, of the cytochrome *b*_6_*f* complex and of the chloroplast ATP synthase, and the enzymes of carbon fixation; the subunits encoded in the chloroplast genome are absent from the reference set by construction. Proteins that regulate carbon fixation are also expressed: Rubisco activase, the Rubisco assembly factor RAF1 [30], and two CP12 proteins, which take part in the regulation of the Calvin–Benson cycle by light [31]. In *C. reinhardtii*, Rubisco is concentrated in the pyrenoid, a compartment of the chloroplast that supplies this enzyme with concentrated CO_2_ [32]. A pyrenoid is present in *S. nivaloides* cysts, where it occupies about 5% of the chloroplast volume [5], and LCIB, a protein of the carbon-concentrating mechanism of *C. reinhardtii*, is expressed. In contrast, we detected no transcript for EPYC1, the protein that links Rubisco molecules in the pyrenoid of *C. reinhardtii* [32]; the composition of the pyrenoid matrix of *Sanguina* remains to be determined.

In the repair cycle of photosystem II (PSII), the damaged reaction centre protein D1 is degraded and replaced. The different steps of this cycle are represented in cysts (Supplementary Table 13). For the degradation of D1, SN_01_03996 and SN_01_04131 are recovered in reciprocal searches with FTSH1 and FTSH2, the two subunits of the thylakoid FtsH protease of *C. reinhardtii* [33], and SN_01_00181 with Deg1, a protease of the thylakoid lumen that takes part in the repair of PSII in *A. thaliana* [34].

For the replacement of D1, cysts express the assembly factor HCF136, the D1 C-terminal processing peptidase and two low-PSII-accumulation proteins, which support the maturation of the new protein and the assembly of reaction centres [35–37]. Five one-helix or early-light-induced proteins, which bind the chlorophyll released during the turnover of D1, are also expressed.

**Fig. 3.**
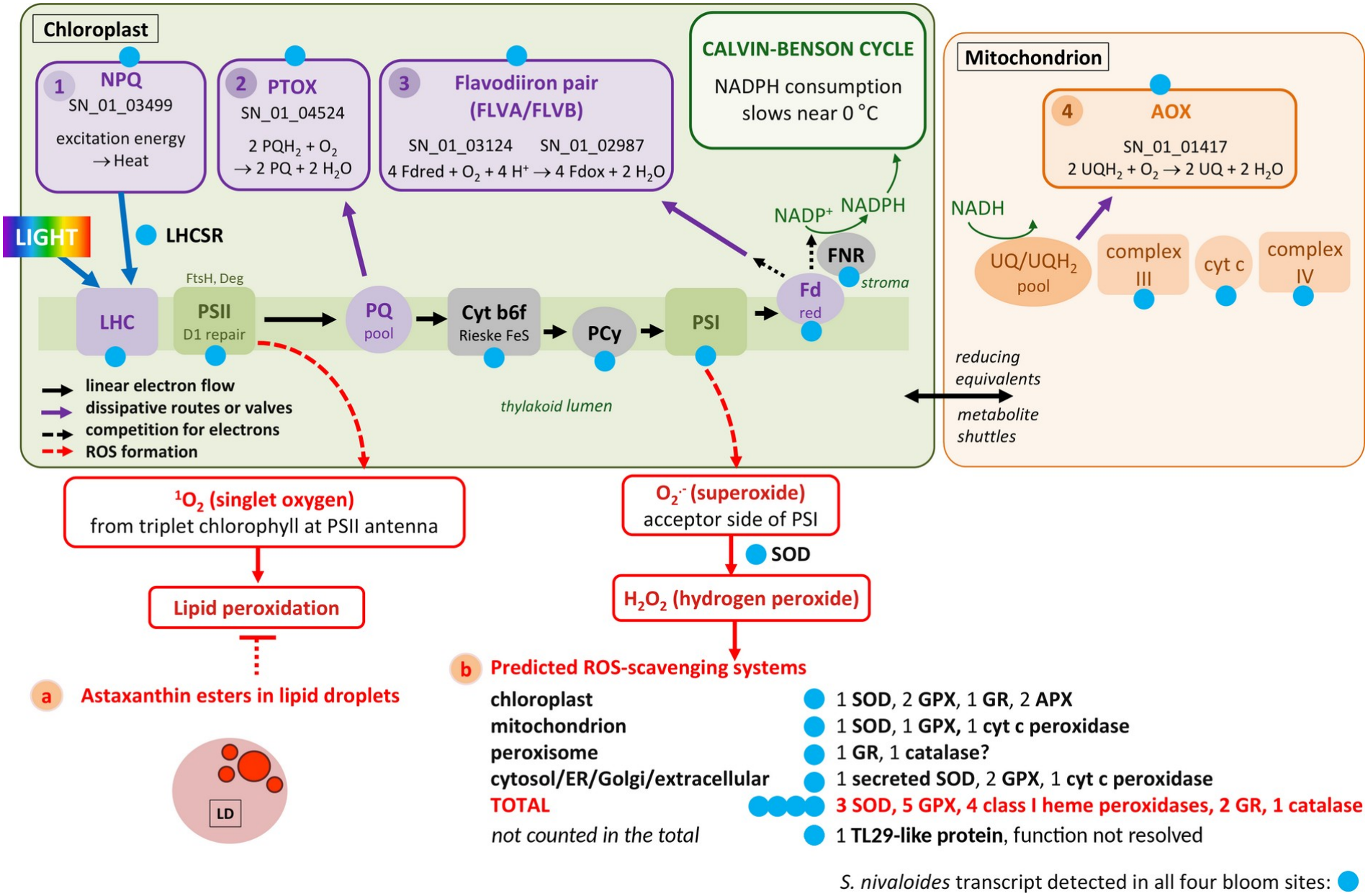
Dissipation of excess light energy and removal of reactive oxygen species (ROS) in *S. nivaloides* cysts. Linear electron flow is shown in black and the four dissipative routes in purple (1, non-photochemical quenching; 2, plastid terminal oxidase; 3, flavodiiron proteins; 4, mitochondrial alternative oxidase). The dashed black arrow shows the competition for reduced ferredoxin, and dashed red arrows show ROS formation. FtsH and Deg are the proteases of the repair cycle of photosystem II (PSII), which degrade the damaged D1 protein. Two systems limit the damage caused by ROS: **a**, astaxanthin esters in lipid droplets, which may interrupt lipid peroxidation (inhibition bar); **b**, enzymes that remove ROS, shown with their predicted location: superoxide dismutases (SOD), glutathione peroxidases (GPX), class I heme peroxidases (ascorbate peroxidases, APX, and cytochrome c peroxidases), glutathione reductases (GR) and catalase. The TL29-like protein, predicted in the chloroplast, is shown separately because its function is not resolved; it is not counted in the total. The question mark indicates that the location of the catalase is not resolved (Supplementary Table 14). Blue circles indicate transcripts detected at all four sites; for photosynthetic and respiratory complexes, they indicate expressed components and not a single gene. NPQ, non-photochemical quenching; LHC, light-harvesting complex; LHCSR, stress-related light-harvesting complex protein; PSII and PSI, photosystems II and I; PQ, plastoquinone; Cyt b6f, cytochrome b6f complex; PCy, plastocyanin; Fd, ferredoxin; FNR, ferredoxin-NADP+ reductase; PTOX, plastid terminal oxidase; FLVA and FLVB, flavodiiron proteins; AOX, alternative oxidase; UQ, ubiquinone; cyt c, cytochrome c; APX, ascorbate peroxidase; TL29, thylakoid lumen protein of 29 kDa; LD, lipid droplet; ER, endoplasmic reticulum.

Four routes that dissipate excess energy are detected in cysts (Fig. 3). For non-photochemical quenching, SN_01_03499 is a candidate for LHCSR, a protein essential for quenching in *C. reinhardtii*, with 85.9% identity to LHCSR3.1, and two transcripts encode proteins of the PsbS type, a PSII subunit involved in the induction of this dissipation in *C. reinhardtii* [29,38,39]. These transcripts are coherent with the quenching measured in cysts, which is lost after 16 h at −5 °C [5]. The three other routes consume electrons. Plastid terminal oxidase (PTOX) acts on the plastoquinone pool, although its role as a sink depends on its proximity to PSII [40]; it has been implicated in acclimation to high light and low temperature in an alpine plant [41,42]. The flavodiiron proteins FLVA and FLVB act downstream of photosystem I (PSI). Each is recovered in reciprocal searches with the corresponding *C. reinhardtii* protein, and in that species the pair reduces oxygen to water during rapid changes in illumination [43,44]. Finally, alternative oxidase acts on the mitochondrial respiratory chain. Cysts express therefore electron sinks at three levels: downstream of PSI, at the plastoquinone pool and in the respiratory chain.

Reactive oxygen species (ROS) are formed when these routes are not sufficient. Cysts express enzymes that remove them: three superoxide dismutases, nine peroxidases, two glutathione reductases and one catalase, whose predicted locations cover most compartments (Fig. 3b; Supplementary Table 14; Supplementary Note 3). The removal of peroxide relies therefore on nine peroxidases distributed in most compartments and on a single catalase, a composition that is expected in a cell that regenerates reducing power continuously.

In *S. nivaloides* cysts, astaxanthin is stored in cytosolic lipid droplets [5]. A direct quenching by the pigment of the singlet oxygen formed at the PSII antenna is unlikely, since singlet oxygen diffuses over less than a few hundred nanometres and only 1.7% of the chloroplast surface lies within 100 nm of a droplet [5]. Within droplets, astaxanthin could interrupt peroxidation chains and protect the stored acyl chains, a role also proposed for the ketocarotenoid esters stored in the zygospores of *C. reinhardtii* [45]. Since lipid droplets are not among the locations examined by DeepLoc, the prediction tool used here (see Methods), the presence of antioxidant enzymes at their surface could not be evaluated. The protection of the photosynthetic apparatus by absorption of a part of the incident light is a distinct mechanism, which these data do not address.

#### Cysts express the genes of starch turnover, of triacylglycerol storage and of the synthesis of phosphorus-free membrane lipids

Light availability in snow is intermittent, and fixed carbon must be transferred to storage molecules. Starch is abundant in freshly sampled cysts and disappears within five days of darkness [5]. In agreement with this observation, the enzymes of starch degradation are expressed, together with a branching enzyme and four transcripts of starch synthesis. The simultaneous expression of enzymes of starch synthesis and degradation is coherent with a capacity for starch turnover. Central carbon metabolism is also represented (Supplementary Table 13): the enzymes of the Calvin–Benson cycle, of glycolysis, of the tricarboxylic acid cycle and of the oxidative pentose phosphate pathway are recovered, with triose-phosphate isomerase as the only step that is not detected, whereas no enzyme specific to the glyoxylate cycle was found (Supplementary Note 3). The carbon released from starch can therefore supply NADPH, cell-wall polymers and, through the synthesis of fatty acids in the plastid, the long-term store of triacylglycerol (TAG).

**Fig. 4.**
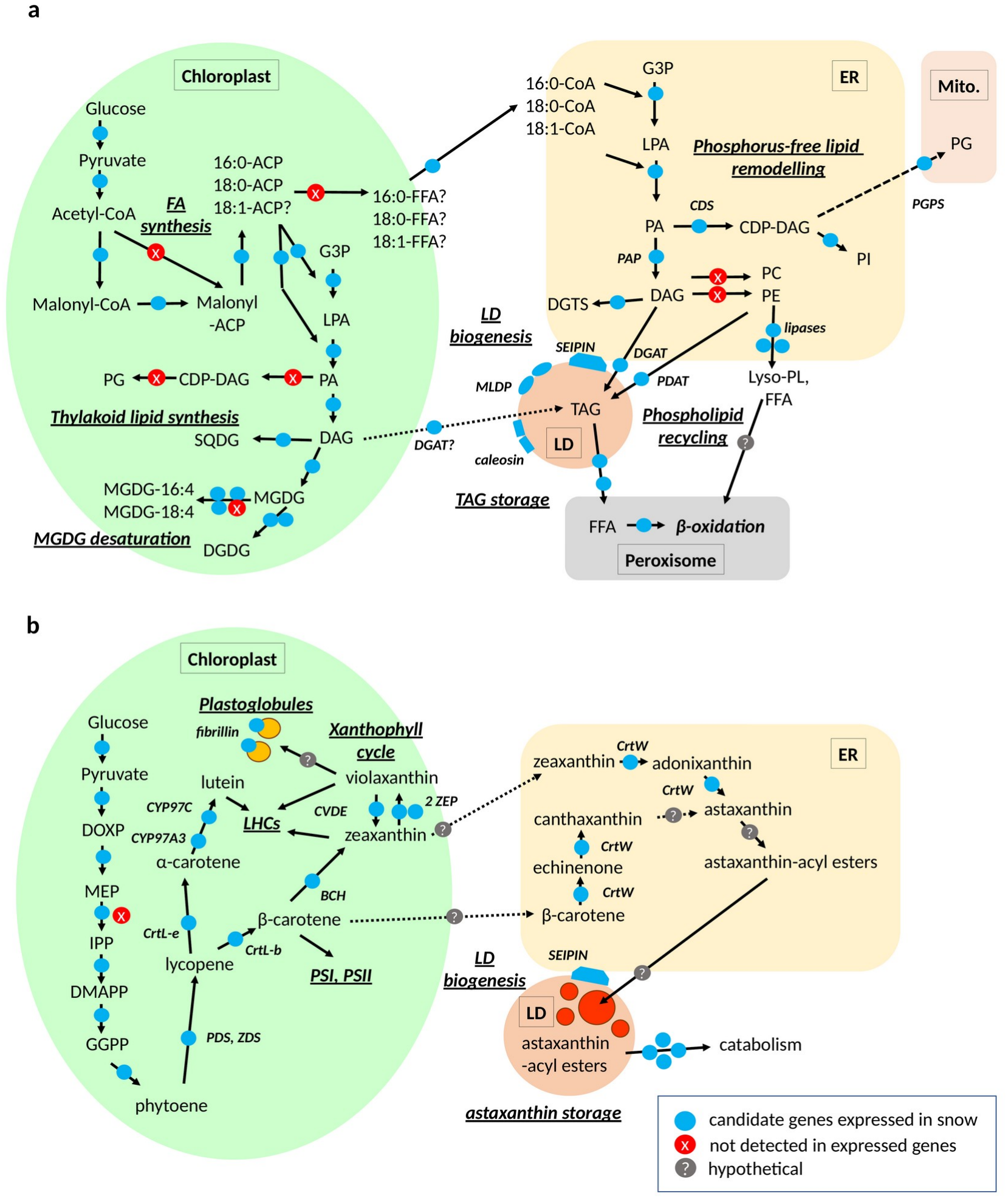
Glycerolipid and carotenoid metabolism expressed by *S. nivaloides* cysts. **a** Glycerolipid metabolism. Reactions are placed in their predicted compartment. Blue circles indicate transcripts detected at all four sites, red crosses indicate non-detection, and grey question marks indicate steps that are not supported by this dataset. CDS, CDP-diacylglycerol synthase; PAP, phosphatidate phosphatase; PGPS, phosphatidylglycerophosphate synthase; DGAT, acyl-CoA:diacylglycerol acyltransferase; PDAT, phospholipid:diacylglycerol acyltransferase; MLDP, major lipid droplet protein. The red crosses in the chloroplast indicate the ketoacyl-ACP synthase of the KAS III type (between acetyl-CoA and malonyl-ACP), the acyl-ACP thioesterases (release of free fatty acids), the plastid pathway of PG synthesis and the plastid ω6 desaturase FAD6 (desaturation of MGDG). ACP, acyl carrier protein; FA, fatty acid; FFA, free fatty acid; G3P, glycerol 3-phosphate; LPA, lysophosphatidic acid; PA, phosphatidic acid; DAG, diacylglycerol; CDP-DAG, CDP-diacylglycerol; TAG, triacylglycerol; PG, phosphatidylglycerol; PI, phosphatidylinositol; PC, phosphatidylcholine; PE, phosphatidylethanolamine; DGTS, diacylglyceryl-N,N,N-trimethylhomoserine; SQDG, sulfoquinovosyldiacylglycerol; MGDG and DGDG, mono- and digalactosyldiacylglycerol; Lyso-PL, lysophospholipid; LD, lipid droplet; ER, endoplasmic reticulum; Mito., mitochondrion. **b** Carotenoid metabolism, with the same conventions. DOXP, 1-deoxy-D-xylulose 5-phosphate; MEP, 2-C-methyl-D-erythritol 4-phosphate; IPP, isopentenyl diphosphate; DMAPP, dimethylallyl diphosphate; GGPP, geranylgeranyl diphosphate; the red cross indicates IspD (2-C-methyl-D-erythritol 4-phosphate cytidylyltransferase); LHCs, light-harvesting complexes; CrtL-b/e, β/ε-lycopene cyclases; PDS/ZDS, phytoene/ζ-carotene desaturases; BCH, β-carotene hydroxylase; CYP97A3/CYP97C, carotene monooxygenases of the lutein branch; ZEP, zeaxanthin epoxidase; CVDE, chlorophycean-type violaxanthin de-epoxidase; CrtW, β-carotene ketolase. The transfer of xanthophylls to plastoglobules is hypothetical.

In cysts, TAG represents 50–80% of total glycerolipids and, together with astaxanthin, fills lipid droplets that occupy 13.5–35.5% of the cell volume [5]. We examined the pathway from the synthesis of fatty acids to lipid droplets (Fig. 4a; Supplementary Data 2). A part of the enzymes of fatty acid synthesis is detected (Supplementary Note 3). For the assembly of TAG, cysts express the acyltransferases of the three steps of acylation of the glycerol backbone [46], with two glycerol-3-phosphate acyltransferases, a lysophosphatidic acid acyltransferase and three diacylglycerol acyltransferases (DGAT). They also express a phospholipid:diacylglycerol acyltransferase, which provides an acyl-CoA-independent route [47]. The proteins of the droplet are represented by the major lipid droplet protein [48], seipin [49] and caleosin. For degradation, SN_01_04198 groups with the TAG lipase SDP1 of *A. thaliana*, which initiates the breakdown of storage oil [50], and with its *C. reinhardtii* orthologue (Supplementary Fig. 18; Supplementary Data 3).

Phosphorus is present at 0.1–1.5 µM in the liquid water fraction of snow and falls to about 0.1 µM in red snow, and the folded plasma membrane of cysts increases the exchange surface by more than 12% [5]. A total of 161 transcripts encode membrane transporters, and seven transcripts are assigned to phosphate transport (Supplementary Note 3). Membrane lipids are a major cellular pool of phosphorus, and the lipids of cysts show two replacements that spare this element: phosphatidylglycerol (PG) is replaced by the sulfolipid sulfoquinovosyldiacylglycerol, and phosphatidylcholine (PC) and phosphatidylethanolamine (PE) by a betaine lipid [5]. The synthesis of both phosphorus-free lipids is expressed (Fig. 4a). The sulfolipid route is complete, and the synthases of the two galactolipids and the betaine-lipid synthase SN_01_03363 are expressed; the betaine lipid can replace PC under phosphate limitation, as reported in cold-adapted *Raphidonema* [51]. The genes expressed are therefore coherent with the two replacements: an anionic phosphorus-free lipid replaces PG in the plastid, and a zwitterionic phosphorus-free lipid replaces PC and PE in endomembranes.

In contrast, several routes to phospholipids are not detected, and the origin of the phospholipids that remain in cyst membranes remains an open question (Supplementary Data 2; Supplementary Fig. 19; Supplementary Note 3).

#### Cysts express a single carotenoid ketolase, which is predicted in the endoplasmic reticulum

The synthesis of astaxanthin requires a carotenoid ketolase, which adds keto groups to the β-rings of carotenoids [45,52]. Fifty transcripts are assigned to carotenoid metabolism (Fig. 4b). Six of the seven enzymes of the plastidial methylerythritol-phosphate pathway, which is the source of isoprenoid precursors in green algae [53], are expressed; the seventh one, IspD, is encoded in both *S. aurantia* assemblies and is not detected. The synthesis of the carotenoid backbone, the lutein branch and the xanthophyll cycle are represented, the latter by two zeaxanthin epoxidases [54] and by the orthologue of the *C. reinhardtii* violaxanthin de-epoxidase CVDE [55]. These enzymes also produce the carotenoids of the photosynthetic apparatus. The present data do not show whether astaxanthin is synthesised de novo, as in *H. lacustris*, or from photosynthetic carotenoids, as in the zygospores of *C. reinhardtii* [45].

A single ketolase is detected. SN_01_01219 is a β-carotene ketolase of 281 residues, which is conserved in the two *S. aurantia* assemblies and shares 55% identity with the ketolase of *C. reinhardtii*. Like the ketolases of *H. lacustris*, it has no C-terminal extension, whereas this extension is present in most Chlamydomonadales that accumulate ketocarotenoids in zygospores only [45]. This protein is predicted in the endoplasmic reticulum (ER; probability of 0.79, against 0.07 for the plastid), with a transmembrane domain and no plastid transit peptide (Supplementary Table 14). This prediction is coherent with two observations: ketolases of this type are integral membrane enzymes [52], and in *H. lacustris* neither ketolase nor hydroxylase was detected among the proteins of purified lipid droplets [56]. A single β-carotene hydroxylase is detected, with a plastid transit peptide. The ketolase may therefore act on a substrate that is already hydroxylated in the plastid, as does the ketolase of *C. reinhardtii*, which converts zeaxanthin into astaxanthin [45]. An additional hydroxylase that was not detected remains possible.

This organisation implies a transfer of carotenoids from the plastid to the endomembrane system. Imaging shows few direct contacts between the chloroplast and lipid droplets [5], and the ER, from which droplets bud, is a possible intermediate. The proteins involved in this transfer are unknown, since, to our knowledge, no carotenoid transporter has been characterised in green algae. For the esterification of astaxanthin, three acyltransferases expressed in cysts are candidates, among which SN_01_00671, a diacylglycerol acyltransferase of type 1 (Supplementary Note 3).

#### Cysts express the genes of desaturases and of pathways to compatible solutes, whereas no ice-binding protein of the known classes is detected

The unsaturation of fatty acids, which is catalysed by desaturases, maintains the fluidity of membranes at low temperature [57]. Several classes of desaturases are expressed in cysts (Supplementary Fig. 20; Supplementary Note 3), a repertoire that is coherent with the presence of 16:4 and 18:4 fatty acids in cyst lipids [5].

Compatible solutes are small organic molecules that cells accumulate under water stress without perturbing their macromolecules [58]. Five systems are supported by the reference set: the pathways to trehalose, raffinose, *myo*-inositol and spermidine, and a glycerol module with three glycerol-3-phosphate dehydrogenases, a glycerol kinase, a glycerol facilitator and three aquaporins. No pathway to glycine betaine, dimethylsulfoniopropionate, ectoine, taurine, mannitol or sorbitol was detected. These metabolites were not measured, and their role in the tolerance to cycles of freezing and thawing remains to be evaluated.

Ice-binding proteins adsorb to ice and interfere with its growth [59], and they are common in ice-associated algae. Most of them carry the DUF3494 domain [9–11,60], and a second type, made of repeated TXT motifs, was described in polar species of *Chlamydomonas* and *Chloromonas* [61,62]. No gene for an ice-binding protein was annotated in the genome of *S. aurantia*, and two explanations were proposed: the removal of these genes with bacterial contaminant sequences, or their absence from algae that live on snow and not on ice [13]. We searched for these proteins in the two species, with a search calibrated on characterised ice-binding proteins for the DUF3494 family, and with 968 proteins recorded as antifreeze, ice-binding or ice-nucleation proteins for the other classes (see Methods; Supplementary Data 4; Supplementary Note 3). The known classes of ice-binding proteins are not detected in the two species of the genus, including in cysts collected in snow. A gene acquired from bacteria could have been excluded by the filters applied to these datasets, and a protein of an unknown class remains possible. This result is nevertheless coherent with the biology of cysts, which are found in the liquid water around ice grains and are sensitive to freezing [5]. In contrast, the reference set contains a protein of the late embryogenesis abundant (LEA) family, SN_01_00152, similar to the HIC6 proteins of *Chlorella vulgaris* [63]; these proteins are recorded as antifreeze proteins in sequence databases, but they are not ice-binding proteins.

### A model of cyst persistence in melting snow

The genes expressed by cysts can now be compared with their physiology, which was established earlier: cysts are found in the liquid water around ice grains, they are photosynthetically active, their lipids show the signature of a phosphorus limitation and they are sensitive to freezing [5]. Cysts express the genes of the repair of PSII, of four routes that dissipate excess energy, of enzymes that remove ROS in most compartments, of the turnover of starch and the assembly of TAG, and of the synthesis of two membrane lipids that spare phosphorus. These functions correspond to a life in liquid water at 0 °C, under high irradiance and with little phosphorus. Functions associated with low temperature are also represented, with the desaturases, the polyunsaturated fatty acids of cyst lipids and the pathways to compatible solutes. In contrast, no ice-binding protein of the known classes is detected, and neither the composition of proteins nor the structure of genes shows a signature shared by cold-adapted species. These two observations depend on the datasets and on the global scale of the comparisons, and they are not by themselves a demonstration. We propose therefore, as a model, that the persistence of *Sanguina* cysts in melting snow relies on photoprotection, carbon management, phosphorus economy and a tolerance to low temperature that does not involve the ice-binding proteins described in other snow algae such as *Chloromonas brevispina* [9,11].

## Conclusions

This study provides a draft genome assembly of *Sanguina nivaloides* and a first description of the genes expressed by its cysts in natural blooms. Two main conclusions can be drawn. First, *Sanguina* belongs to one of four distinct lineages containing snow algae, which diverged from the other Chlamydomonadales in close succession. Under the CIR clock model, the earliest of these divergences fall within the Cryogenian, which supports the hypothesis of a diversification at the time of global glaciations. This hypothesis depends on the model, and the date at which lineages diverged is not the date at which life on snow was acquired. Second, the cyst, although it is a walled and immotile cell, expresses the genes of an active metabolism, from photosynthesis and central carbon metabolism to the synthesis of membrane lipids, triacylglycerol and astaxanthin. The single carotenoid ketolase predicted in the endoplasmic reticulum suggests that the last steps of astaxanthin synthesis take place outside the plastid. Together with the physiology of cysts, the genes expressed support a model in which persistence in the liquid water of melting snow relies on photoprotection, carbon management, phosphorus economy and a tolerance to low temperature that does not involve the known ice-binding proteins. Each element of this model is a hypothesis that can be tested by the biochemical characterisation of the candidate genes, by the search for the same functions in other lineages of snow algae, by the sequencing of a complete genome of *S. nivaloides* from a strain in culture, and by the comparison of cysts with cultured cells when cyst formation can be controlled.

## Methods

### Field sampling

Four red snow blooms (SN_01–SN_04) were collected from high-altitude alpine sites in the French Alps between June 2023 and June 2024 (Supplementary Table 1). SN_01 and SN_02 were collected during the summer of 2023 from Vallon Roche Noire (SN_01; 6.3832°E, 45.0549°N; 12 June 2023) and Col des Rochilles (SN_02; 6.4714°E, 45.0848°N; 13 June 2023). SN_03 and SN_04 were sampled the following year from Col du Galibier (SN_03; 6.4031°E, 45.0637°N; 28 June 2024) and Tarentaise Valley (SN_04; 7.0677°E, 45.4551°N; 7 June 2024). A fifth bloom, collected at Vallon Roche Noire (6.3947°E, 45.0487°N) on 18 June 2021, was used for short-read DNA sequencing (Supplementary Table 1). Samples were immediately placed in isothermal bags and transported to the laboratory without evidence of melting. Upon arrival, all samples were stored at −70 °C until further processing. For SN_01 and SN_02, the pH and the conductivity of the snow were measured in the laboratory in triplicate with a calibrated portable pH meter fitted with a conductivity probe (SevenGo, Mettler Toledo; Supplementary Table 1).

### Sample pre-processing

Prior to nucleic acid extraction, the frozen samples were thawed and kept in melting ice (0 °C) during all the following steps, until freeze-drying. They were sequentially filtered through a mesh filter to remove macroscopic debris such as insect fragments, pollen grains, and particulate matter. The filtrate was transferred to a large beaker placed on ice and allowed to sediment for approximately 2 hours, after which the overlying supernatant was carefully aspirated to yield a cell-enriched concentrate. For SN_02, an additional sequential filtration step through 40 µm and 20 µm filters was applied prior to freeze-drying in order to further enrich the algal fraction and minimise contamination ahead of genomic DNA extraction.

## Nucleic acid extraction

### Total RNA extraction

Total RNA was extracted from the four blooms (SN_01–SN_04), from cells frozen after collection. Cell concentrates were lyophilised overnight using a freeze-dryer. Approximately 0.2 g of lyophilised material was cryogenically ground to a fine powder using a mortar and pestle pre-chilled with liquid nitrogen, a step required for the disruption of the rigid cell wall of *Sanguina* cysts. Total RNA was subsequently extracted using the RNeasy Plant Mini Kit (Qiagen, Hilden, Germany) according to the manufacturer’s instructions. This kit was preferred to in-house protocols because it removes more efficiently the pigments that are co-purified with RNA and inhibit downstream reactions.

To eliminate genomic DNA contamination, an on-column DNase I digestion step was performed on the RNeasy Mini spin column after the RW1 wash. Briefly, a digestion mix was prepared as follows: for each reaction, 1 µL of DNase I (1 U µL^−1^; ThermoFisher Scientific, Waltham, MA, USA), 1 µL of 10× Reaction Buffer with MgCl_2_, and RNase-free water were combined to a final volume of 10 µL per µg of input RNA. A total of 500–600 µL of this digestion mix was applied directly onto the RNeasy spin column membrane. The column was then incubated at 37 °C for 30 min, followed by a wash with 350 µL of RW1 buffer to stop the reaction. Final elution was performed in a volume of 40 µL of RNase-free water, and 1 µL of RiboLock RNase Inhibitor (40 U µL^−1^; ThermoFisher Scientific) was immediately added to each eluate to prevent RNA degradation during downstream handling.

RNA concentration was quantified using a NanoDrop 2000 spectrophotometer (ThermoFisher Scientific), and RNA integrity was assessed using a TapeStation 4150 system (Agilent Technologies, Santa Clara, CA, USA). Only samples with an RNA concentration ≥ 100 ng µL^−1^ and an RNA Integrity Number (RIN) ≥ 6 were retained for sequencing. All four extracts met these quality thresholds.

### Genomic DNA extraction

Genomic DNA was extracted with the same protocol from a bloom sampled at Vallon Roche Noire on 18 June 2021, for short-read sequencing, and from SN_02, for long-read sequencing. The freeze-dried, pre-filtered cell concentrate (see Sample Pre-processing) was cryogenically homogenised as described above. DNA was extracted using the DNeasy Plant Mini Kit (Qiagen) following the manufacturer’s recommendations. This kit yielded DNA of higher integrity than the QIAGEN Genomic-Tip 100/G protocol, which was evaluated in parallel, probably because of the high polysaccharide and pigment content of the sample. For SN_02, the DNA integrity number (DIN) was assessed by TapeStation 4150 (DIN = 7.2; estimated mean fragment length ≈ 19,000 bp). A total of approximately 6 µg of high-molecular-weight DNA was submitted for sequencing.

### Transcriptomic and genomic sequencing

All nucleic acid samples were shipped on dry ice to Sequentia Biotech (Barcelona, Spain), which coordinated sequencing through BMKGENE (Germany).

For transcriptomic profiling, blooms SN_01–SN_04 were subjected to strand-specific mRNA sequencing (directional mRNA-seq). Libraries were prepared using poly(A) enrichment to selectively capture polyadenylated transcripts and deplete ribosomal RNA. Sequencing was performed on the Illumina NovaSeq X platform with paired-end 150 bp reads (PE150), generating a minimum of 12 Gb of raw data per sample.

For genome assembly, a hybrid sequencing strategy was employed. Long-read sequencing of the DNA of SN_02 was performed using Oxford Nanopore Technology (ONT), generating 8 Gb of data (SRR41892267 and SRR41892268) to improve assembly contiguity and resolution of repetitive genomic regions. Short reads were obtained from the bloom sampled at Vallon Roche Noire in June 2021. Libraries constructed with the Illumina TruSeq Nano DNA kit following the manufacturer’s protocol were sequenced on the Illumina MiSeq platform with paired-end reads of 300 bp, in two runs (35.4 million read pairs; SRR34023403, BioProject PRJNA1266601). DNA of the same bloom was also sequenced on the Illumina NovaSeq 6000 platform with paired-end reads of 150 bp, yielding 10 Gb (SRR41892291).

### Read trimming

RNA and DNA raw reads were trimmed using Trim Galore [64] (v0.6.10, options --paired -j 5 -q 25 --length 25). Bases with a quality score below 25 were trimmed from the ends of the reads, and the reads shorter than 25 nucleotides after trimming were discarded.

### Metatranscriptomic assembly and *Sanguina nivaloides* gene extraction

Metatranscriptomic data from red snow blooms collected at four locations in the French Alps were processed using a standardised pipeline (Supplementary Fig. 1). Trimmed reads were first assembled with RNAspades [65] (v3.15.5; options: -m 60 -t 15). Only transcripts longer than 200 nucleotides were retained for downstream analyses. Open reading frames (ORFs) were predicted using TransDecoder v5.7.0 [66] without external evidence. Predicted ORFs were then clustered at 95% sequence identity using CD-HIT [67] (v4.8.1; options: -c 0.95 -n 5 -M 16000 -d 0 -T 8), and the longest ORF from each cluster was retained. Two sets of transcripts were then generated for each site (Supplementary Fig. 1). The first one, called the consensus set, was designed to capture genes most consistently expressed across the four independent red snow samples. To this end, only transcripts shared among all samples were retained. Shared genes were identified using a clique-based approach built from BLASTP reciprocal best hits (RBH) between all sample pairs, computed with DIAMOND [68] (v2.1.8; options: --outfmt 6 --max-target-seqs 1 --evalue 1e-10). Proteins detected in all samples form cliques, which were extracted using a custom Python script. To verify that these transcripts originate from the same species, their sequencing depth was compared in the metagenomic data. The metagenomic reads from a red snow bloom sampled at Vallon Roche Noire in June 2021 (Illumina NovaSeq reads, SRR41892291) were mapped using BWA [69] onto the consensus sets of the four sites. Coverage and sequencing depth were assessed, and the same thresholds were applied to the four sets (coverage above 80%; depth from 8X to 27X; Supplementary Figs. 3–4). In addition, transcripts with a depth higher than 27X were included when their best hit was a *Sanguina aurantia* protein. Taxonomic assignments based on best BLASTP hits against the NR database were performed at each step to validate filtering (Supplementary Fig. 5). The second one, called the large set, was designed to provide a more comprehensive set of *S. nivaloides* genes for phylogenomic analyses, without requiring their presence in all samples. All predicted ORFs were searched against the NR database (June 2023) using DIAMOND [68] (v2.1.8; options: --outfmt 6 --max-target-seqs 1 --evalue 0.001). Protein datasets from *S. aurantia* and *Sphaerocystis* sp. CCCryo 101-99 were added to the database to improve detection sensitivity. Only transcripts with a Chlorophyta protein as best hit were retained. Since several species of green algae may coexist in a bloom, the same filtering based on sequencing depth was applied. Transcripts with sequencing depth higher than 8X were retained for each sampling site. Assembly and annotation completeness were assessed using BUSCO [70] for both sets (Supplementary Table 2).

### Metagenomic assembly

Due to the limited amount of DNA of the alga and the high input requirements of long-read sequencing, a hybrid assembly strategy was adopted. MetaSPAdes [71] was used to assemble Nanopore (SRR41892268, SRR41892267) long reads together with Illumina MiSeq (SRR34023403) and NovaSeq (SRR41892291) short reads. Only contigs longer than 3 kb were retained. To identify *S. nivaloides* contigs, Tiara [72] was first used to extract eukaryotic sequences from the unfiltered assembly. Genome binning was then performed with MetaBAT2 [73] using trimmed Illumina reads. To identify Chlorophyta bins, the large *S. nivaloides* transcripts of SN_01 (Vallon Roche Noire) were mapped onto the whole assembly. Of the 15,090 transcripts of this set that mapped to the assembly, 4,738 mapped to bin 9, 4,424 to bin 14 and 4,969 to unbinned contigs; the other bins received 959 transcripts in total (Supplementary Table 3). To determine which bin corresponded to *S. nivaloides*, the Illumina MiSeq reads were mapped by BWA [69] to each bin and to the consensus set of SN_01 (Supplementary Fig. 2; SRR34023403). Bin 9 was retained, since its distribution of sequencing depth was similar to that of the consensus set. Tiara [72] was then applied again to refine and obtain the final *S. nivaloides* MAG.

### Metagenomic and metatranscriptomic annotation

Gene prediction was performed using BRAKER3 [74] (v3.0.3; option: --gff3 --threads 20) with the Viridiplantae protein database from OrthoDB v12 [70]. Protein datasets from the genomes of *S. aurantia* isolates A and B [13], available in GenBank under GCA_040746505.1 and GCA_040746525.1, were added to improve annotation specificity. Only primary transcripts (annotated as t1) were retained. Gene models with both a start and a stop codon were counted as complete: 12,086 of the 23,109 gene models are complete, and 11,019 of the 11,023 incomplete ones end at the end of a contig. To validate annotations, all predicted proteins were searched against the NR database (June 2023). Contigs for which annotated proteins lacked Chlorophyta hits were removed. Assembly and annotation completeness were evaluated using BUSCO [70] (Supplementary Table 2). Functional annotation of predicted proteins was performed using FANTASIA [28], which assigns Gene Ontology (GO) terms based on protein language model embeddings. GO enrichment analyses were performed using Fisher’s exact test and the elim algorithm, which takes the hierarchy of GO terms into account, as implemented in topGO [75]; terms with p < 0.05 were retained. Overrepresented and underrepresented terms were tested separately, with one-sided tests. To avoid biases introduced by gene fragmentation or the presence of alternative transcripts in the metatranscriptomic dataset, reciprocal best hits (RBH) between *S. nivaloides* and *S. aurantia isolate B* were used as the foreground gene set, with the complete *S. aurantia* proteome serving as the background. This approach limits the artefacts due to the reconstruction of genomes from environmental samples.

### Phylogenomic analysis

Phylogenomic analyses followed a protocol similar to that described in Lindsey et al. [20]. A dataset comprising 45 genomes and 103 transcriptomes was assembled (Supplementary Table 4). A training set of 10 Archaeplastida taxa (1 Rhodophyta, 5 Streptophyta, and 4 Chlorophyta) from the Phytozome database was used to identify single-copy orthologous genes. Orthofinder v2.3.8 [76] identified 284 orthologous groups present as single copies in all taxa of the training set. These genes were aligned using MUSCLE v3.8.31 [77], and profile Hidden Markov Models (HMMs) were built with HMMER3 [78]. Orthofisher v1.1.3 (options -b 0.95) [79] was then used to retrieve homologous sequences from the full dataset. Amino acid sequences were aligned with MUSCLE v3.8.31 [77], yielding 284 untrimmed alignments, which were subsequently trimmed using TrimAl v1.4.1 [80] (options -automated1). Next, only alignments containing more than 200 amino acids and at least 50 informative sites were selected for the phylogenetic analysis, which resulted in 181 genes. The best-fit substitution model for each gene was determined using ModelFinder [81] under the Akaike Information Criterion (AIC) (Supplementary Table 5). Two types of phylogenies were inferred. First, a coalescent-based species tree was constructed using ASTRAL v5.7.8 [82], based on gene trees inferred with IQ-TREE v2.3.4 [83] under gene-specific models. Second, concatenated analyses were performed: (i) using a single model for the entire supermatrix (LG+F+R10), and (ii) using partitioned models for each gene (Supplementary Table 5). Gene concordance factors (gCF, percentage of the decisive gene trees that contain a branch) and site concordance factors (sCF, percentage of the informative sites that support a branch) were calculated with IQ-TREE (Supplementary Table 6).

### Time-calibrated phylogeny

To identify genes evolving in a clock-like manner and reduce computational burden, SortaDate [84] was used to select a subset of 16 genes from the 181-gene dataset, ranked by bipartition support scores (45–56%) and root-to-tip variance. Relaxed molecular clock analyses were performed with PhyloBayes 4.1b [85] under the Cox–Ingersoll–Ross (CIR), log-normal autocorrelated (LN), uncorrelated gamma (UGAM), white-noise (WN) and strict clock (CL) models. The LG substitution model with discrete gamma rate heterogeneity and a birth–death prior was applied. Red algae (Rhodophyta) were specified as an outgroup. A total of 12 fossil calibrations were used, with soft bounds allowing limited deviations (Supplementary Table 7). Two other calibrations listed in this table, for Botryococcus braunii and for the Ulotrichales, were not applied. The root age (divergence of red and green algae) was constrained to a maximum of 2,000 Ma. As for the other calibrations, this bound is soft: under the uncorrelated gamma and white-noise models, the 95% interval of the root age extends beyond it (Supplementary Table 8). Two independent Markov chain Monte Carlo (MCMC) chains were run for each model, for 18,793 to 25,406 cycles. Node ages were computed with one sample every ten cycles; the first 2,000 cycles were discarded as burn-in, and the node ages of the two chains were compared (Supplementary Table 9). The ages given in the text are the means of the two chains. Convergence was assessed with tracecomp, a program of the PhyloBayes package, on the same chains, with the same burn-in. Under the uncorrelated gamma, white-noise and strict-clock models, all parameters had an effective sample size above 300 and a relative difference between chains below 0.1. Under the CIR model, the relative difference between chains was below 0.1 for all parameters, and the effective sample size was above 250 for all parameters except two, the parameter mu (100) and the scale of the tree, which corresponds to the age of the root (70). Under the log-normal model, the scale of the tree had an effective sample size of 36 and a relative difference of 0.46, so that the two chains of this model have not converged for the age of the root. The mean ages of the nodes are nevertheless close in these two chains, with a median difference of 0.8% and a maximal difference of 3.6% over the 147 nodes (Supplementary Table 9). The ages obtained with the log-normal model are therefore given for information, and the range of ages over the models was also calculated without this model. As a control, the maximum-likelihood tree of the 181 genes was dated with LSD2 [86] under a strict clock, with the tips at age 0, the 14 fossil calibrations of Supplementary Table 7 as hard bounds, including the two that were not applied in the Bayesian dating, and a maximal root age of 2,000 Ma (options -z 0 -s 71743 -r k -f 100). The nodes that carry the calibrations and the bounds applied are given in Supplementary Table 8. Each calibration was then removed in turn. The distances from the node of the last common ancestor of the Chlamydomonadales (crown node) to the tips were measured on the same tree.

### Amino acid composition analysis

For comparative analysis of amino acid composition, four categories of Chlorophyceae were defined taking into account environmental contexts (Supplementary Tables 10–11), restricted to species with available genome data. The mesophilic category corresponds to species with optimal growth temperatures above 15 °C, primarily from the *Volvox* and *Chlamydomonas* genera. The category of species resistant to oxidative stress corresponds to bloom-forming species that do not live in snow and are known to resist the oxidative stress caused by high salt or high light (*Dunaliella salina* and *Haematococcus lacustris*). The psychrotolerant category groups species with optimal growth temperatures of 15 °C or lower [87]. Although some may be strictly psychrophilic [88–90], the broader ‘psychrotolerant’ sense was used due to limited ecological data. The *Sanguina* category includes two *S. aurantia* genomes and the *S. nivaloides* MAG presented here.

### Functional annotation of *S. nivaloides* genes expressed in red snow

The reference set comprises 5,003 proteins predicted from transcripts detected at all four sites, corresponding to 4,962 loci. The set is therefore robust for presence but cannot establish absence at the organism level. Annotation combined BLAST-based similarity searches and FANTASIA protein-language-model embeddings [28]; 1,503 entries lack an informative similarity match. Of the 5,003 proteins, 4,063 have their best match in *S. aurantia*. Because most *S. aurantia* proteins lack functional descriptions, Supplementary Data 1 reports both the highest-scoring match and the highest-scoring annotated match, from which functional annotations were derived. The genes psbA, psbB, psbC, psbD, psaA, psaB, psaC, petA, petB, petD, atpA, atpB, atpE, atpF, atpH, atpI and rbcL are encoded in the chloroplast genome and are not expected among transcripts obtained after poly(A) enrichment. The psychrophilic snow alga CCCryo 101-99 [91] accounts for 247 best matches. Entries were assigned to 21 categories with explicit rules, each made of terms to find and terms to exclude, tried in a fixed order. The rules were applied separately to the description of the highest-scoring annotated match and to the description of the best homologue in the *A. thaliana* proteome (RefSeq, TAIR10.1; phmmer, E value of 10⁻⁵ or lower). The *A. thaliana* homologue alone assigned a category only when its E value was 10⁻³⁰ or lower and when the alignment covered at least half of the protein. Entries for which the two descriptions indicated different categories were examined individually. Each entry belongs to one category, and 1,664 entries are classified; the basis of each assignment is given in Supplementary Data 1. The candidates of the acyl-lipid framework described below (Supplementary Data 2) that these rules had not classified were placed in the lipid metabolism category. Thirty-two entries discussed in the text were added to the categories after targeted searches; they carry a dedicated qualifier in Supplementary Data 1. Three proteins of lipid droplets discussed in the text, the seipin, the major lipid droplet protein and the phospholipid:diacylglycerol acyltransferase, were identified by sequence search. These three entries are listed in a separate sheet of Supplementary Data 1.

In the specific case of acyl-lipid genes, annotation was assigned against a manually curated framework of 274 reactions across 12 compartments and processes, based on characterised enzymes from *A. thaliana* and *C. reinhardtii* [46,92,93]. Reference proteins were searched by Smith–Waterman local alignment with a k-mer filter [94] (SWORD) against the *S. nivaloides* reference set and both *S. aurantia* proteomes, using sequence only. Candidates were retained only when reciprocal searches recovered a reference protein assigned to the same reaction. Of 274 reactions, 239 could be tested and 35 lacking a reference gene were not considered absences. Three protein families in which alignment scores did not resolve paralogues were examined by phylogeny (see Phylogeny of lipid gene families). Sensitivity was assessed with ribosomal proteins searched through the same pipeline: 44/53 were recovered from the expressed transcripts, 45/53 from the assembly of *S. aurantia* isolate A and 47/53 from that of isolate B, with the weakest true positive at an E value of 1.7 × 10⁻⁵, which corresponds to a non-recovery rate of 11–17% for this protein family; this rate cannot be extended to all protein families.

Selected pathways were additionally searched using characterised proteins rather than annotation text. For global analyses, queries were searched using BLASTP. For refined analyses, queries were aligned by Smith–Waterman against the *S. nivaloides* reference set and both *S. aurantia* assemblies, and reported matches were verified reciprocally. Query sequences were: *C. reinhardtii* FLVA (Cre12.g531900; XM_001699293.1; Cre12.g531900_4532.1.p) and FLVB (Cre16.g691800; XM_001692864.1; Cre16.g691800_4532.1.p); glutathione synthetases *A. thaliana* P46416/GSH2 and *C. reinhardtii* A0A2K3CPI0/CHLRE_17g708800v5; and *C. reinhardtii* Rubisco activases P23489, A0A2K3CQ57/CHLRE_17g718950v5 and Q6SA05/CHLRE_04g229300v5. The phospholipid pathways were searched with the corresponding enzymes of *S. aurantia* as queries.

To search for ice-binding proteins, domains were annotated with InterProScan [95], using Pfam [96] as the primary source. The DUF3494 ice-binding profile PF11999 was searched with pyhmmer [97] against the *S. nivaloides* reference set, both *S. aurantia* assemblies and five negative-control proteomes. Characterised ice-binding proteins were used both as queries and to assess family-specific sensitivity: AIC65769.1–AIC65771.1 from *C. brevispina* and ARM65346.1–ARM65353.1 from *Chlamydomonas* sp. ICE-MDV. The Pfam model PF11999 was applied with its gathering threshold (28.7 bits). It recovered the eleven proteins (144 to 435 bits) and twelve ice-binding proteins of diatoms (182 to 229 bits), and it returned no match above the threshold in the reference set, in the two *S. aurantia* proteomes (highest score, 13 bits), or in the control proteomes of *Saccharomyces cerevisiae*, *Klebsormidium nitens*, *Marchantia polymorpha*, *Haematococcus lacustris* and *Dictyostelium discoideum* (84,310 proteins). A second profile, built from the eleven proteins (FAMSA, HMMER), gave the same result. Used as queries, the eleven proteins recovered each other (E values from 10⁻²⁴ to 10⁻⁸¹ between the two species) and no protein of *Sanguina* (lowest E value, 2 × 10⁻³). Results are given in Supplementary Data 4. To cover the other structural classes, the proteins recorded in the NCBI protein database as antifreeze, ice-binding, ice-structuring, ice-nucleation, ice-recrystallisation-inhibition or thermal hysteresis proteins were collected for algae, plants, fungi, bacteria, archaea and animals (968 distinct sequences) and grouped into 112 families by sequence similarity (phmmer, E ≤ 10⁻⁸, single linkage). Representative sequences of each family (290 in total) were used as queries (phmmer, E ≤ 10⁻³ for a database of 20,000 sequences) against the reference set and the two *S. aurantia* proteomes, with the proteomes of *C. reinhardtii* and *A. thaliana* as controls. A profile was built from eleven ice-binding proteins of the TXT-repeat type (*Chlamydomonas* sp. CCMP681, Chloromonas sp. KNF0032 and Chloromonas sp. KSS) and applied to the same datasets. A match was retained only when its score exceeded the scores obtained in the control proteomes and when it did not concern a sequence of low complexity.

Subcellular localisation was predicted with DeepLoc 2.1 [98]. Since predictors trained on land plants lose accuracy with evolutionary distance [99], this method was calibrated against 16 *S. nivaloides* proteins of unambiguous localisation: all 10 proteins of thylakoid lipid synthesis or of the Calvin–Benson cycle were assigned to the plastid and none of six endomembrane or cytosolic controls were (Supplementary Table 14). One of these six controls, the lipase SN_01_04198, was assigned to the mitochondrion and to the ER with similar probabilities (0.62 and 0.60); mitochondrial predictions are therefore reported with caution. The predictions cited in the text and in Fig. 3b are given in Supplementary Table 14. Eight of these proteins lack the initial methionine, so that a targeting peptide may be missing. Two locations are not resolved: the catalase SN_01_00822 carries a peroxisomal targeting signal and a mitochondrial transit peptide, and SN_01_03422 has similar probabilities for the plastid (0.61) and the ER (0.59). TargetP 2.0 [100] was run in parallel but recovered only four of the ten plastid controls; its predictions were not used to interpret non-detections.

### Phylogeny of lipid gene families

Three protein families were examined by phylogeny: the membrane-bound fatty acid desaturases, the patatin-domain lipases and the type 2 phosphatidate phosphatases (Supplementary Figs. 18–20). Members of each family were identified with the Pfam models PF00487, PF01734 and PF01569 [96], applied with their gathering thresholds through PyHMMER [97] to the reference set of *S. nivaloides*, to the predicted proteomes of the two *S. aurantia* isolates (GenBank GCA_040746505.1 and GCA_040746525.1) and to the characterised enzymes of *A. thaliana* and *C. reinhardtii*. Sequences that cover at least half of the Pfam model were retained, with one protein per locus, so that each tree contains only proteins that share the domain of the family. For the alignment, the region matching the Pfam model was extended to the region matching a profile built with HMMER from the characterised enzymes, aligned with FAMSA [101]. Regions were aligned with FAMSA and trimmed with trimAl, option gappyout [80]. Maximum-likelihood trees were inferred with IQ-TREE 2 [83], under the model selected by ModelFinder [81] among the LG, WAG, JTT, VT, PMB, Blosum62, rtREV, cpREV and Dayhoff matrices (LG+F+I+R4 for desaturases, LG+G4 for patatin-domain lipases, LG+F+I+R3 for phosphatidate phosphatases), with 1,000 ultrafast bootstrap replicates [102]. Trees are unrooted and are drawn with midpoint rooting. Sequences, alignments and trees are provided in Supplementary Data 3.

The enzymes of the methylerythritol-phosphate pathway and isopentenyl-diphosphate isomerase were searched with the *A. thaliana* proteins as queries (phmmer, E value of 10^−5^ or lower) in the same three datasets. A candidate was retained when its best match in the *A. thaliana* proteome (RefSeq, TAIR10.1) was the query enzyme. The proteins of the repair cycle of PSII were searched in the same way in the reference set, with the proteins of *A. thaliana* and *C. reinhardtii* as queries; a candidate was retained when its best match in the proteome of the query species was the query protein. The enzymes of the Calvin–Benson cycle, of glycolysis, of the tricarboxylic acid cycle, of the oxidative pentose phosphate pathway and of the glyoxylate cycle were searched in the reference set with the *A. thaliana* proteins as queries (phmmer, E value of 10⁻²⁰ or lower); a candidate was retained when its best match in the *A. thaliana* proteome was an isoform of the query enzyme. The correspondence between steps, *A. thaliana* proteins and candidates is given in Supplementary Table 13.

### Statistical analyses

GO enrichment was tested with Fisher’s exact test and the elim algorithm of topGO (p < 0.05). Differences in amino acid frequencies between groups of species were tested with the exact two-sided Wilcoxon rank-sum test. For each amino acid, the four groups were compared two by two and the six p values were adjusted with the Benjamini–Hochberg correction; differences with an adjusted p value below 0.05 were considered significant. The correction was not extended across the 20 amino acids. Differences between groups are also given as the difference of mean frequencies relative to the mesophilic mean (Supplementary Table 12). The GC content of coding sequences was calculated from the coding sequences of the 16 assemblies available in GenBank (sequences of at least 150 nucleotides and of a length multiple of three). For *S. nivaloides*, it was calculated from the longest open reading frame of each transcript of the reference set (at least 60 codons, on either strand; 4,986 transcripts and 1,958,403 codons); for the 47 proteins of the reference set used in other analyses, this open reading frame encodes the predicted protein. In a sample of 600 of these open reading frames, 489 have a homologue in *S. aurantia* (phmmer, E value below 10^−10^), and the GC content is 56.4% in *S. nivaloides* and 64.5% in the *S. aurantia* homologues. The value of *S. nivaloides* is 2 percentage points below the range of the species used for the regression, and the values expected for this species are therefore a moderate extrapolation. The main axis of variation of amino acid composition was obtained by principal component analysis of the log-transformed frequency ratios of the 20 datasets. For each amino acid, the frequency ratio was regressed on coding GC content in the 14 species other than *Sanguina*, and the values of the three *Sanguina* datasets were compared with the 95% prediction interval of this regression. The same comparison was made for each of the 14 other species, with a regression calculated without the species examined. The sensitivity of node ages to the clock model was summarised over the 147 nodes of the dated tree: difference between the two chains of each model, ratio of mean ages between models, difference between the highest and the lowest of the five mean ages relative to their median, and proportion of nodes whose 95% intervals overlap (Supplementary Table 9).

## Data availability

The sequencing reads are available in the NCBI Sequence Read Archive under BioProject PRJNA1563444 (metagenome: SRR41892267 and SRR41892268 for the Nanopore reads, SRR41892291 for the Illumina NovaSeq reads; metatranscriptomes: SRR41892266 for SN_01, SRR41892269 and SRR41892270 for SN_02, SRR41892271 for SN_03 and SRR41892272 for SN_04) and, for the Illumina MiSeq reads, under BioProject PRJNA1266601 (SRR34023403). In the SRA records of SRR41892291 and SRR34023403, the instrument names are exchanged; the platforms given here are the correct ones. The assembly of the metagenome-assembled genome is available in GenBank under BioProject PRJNA1563444 (accession JCHXLY000000000). The metagenome-assembled genome with its annotation, the transcript and protein sets of the four sites, the alignments and the trees of the 181 genes and the files of the molecular dating are available in Zenodo (https://doi.org/10.5281/zenodo.24543157). The data underlying the figures and the tables are provided in the Supplementary Tables and in the Supplementary Data files.

## Code availability

All command lines and scripts used to generate the results are available in a GitHub repository (https://github.com/Alpalga/Metagenome_and_metatranscriptome_S_nivaloides).

## Acknowledgements

This work was supported by the French National Research Agency (GRAL Labex ANR-10-LABEX-04, EUR CBS ANR-17-EURE-0003, CDP Glyco@Alps ANR-15-IDEX-0002, Alpalga ANR-20-CE02-0020, and DIM ANR-21-CE02-0021), the Institut Carnot 3BCAR, and the Kilian Jornet Foundation. P.G.-T. was supported by the CNRS 80 Prime PhD and MITI programmes.

## Author contributions

P.G.-T., E.C. and E.M. designed the study. P.G.-T., J.A.E., G.V., L.R. and E.M. collected the samples. J.A.E. and G.V. prepared the samples and extracted the nucleic acids. P.G.-T. carried out the metagenomic, metatranscriptomic, phylogenomic and dating analyses, under the supervision of E.C. B.B.R. and L.Q. contributed the genome data of *S. aurantia* and their analysis. R.K. and A.A. contributed to the analysis and to the interpretation of the data. E.M. carried out the analysis of the genes expressed in cysts. P.G.-T. and E.M. wrote the manuscript, with contributions from E.C. All authors revised and approved the manuscript.

## Supplementary Information

### Supplementary Figures

**Supplementary Fig. 1.**
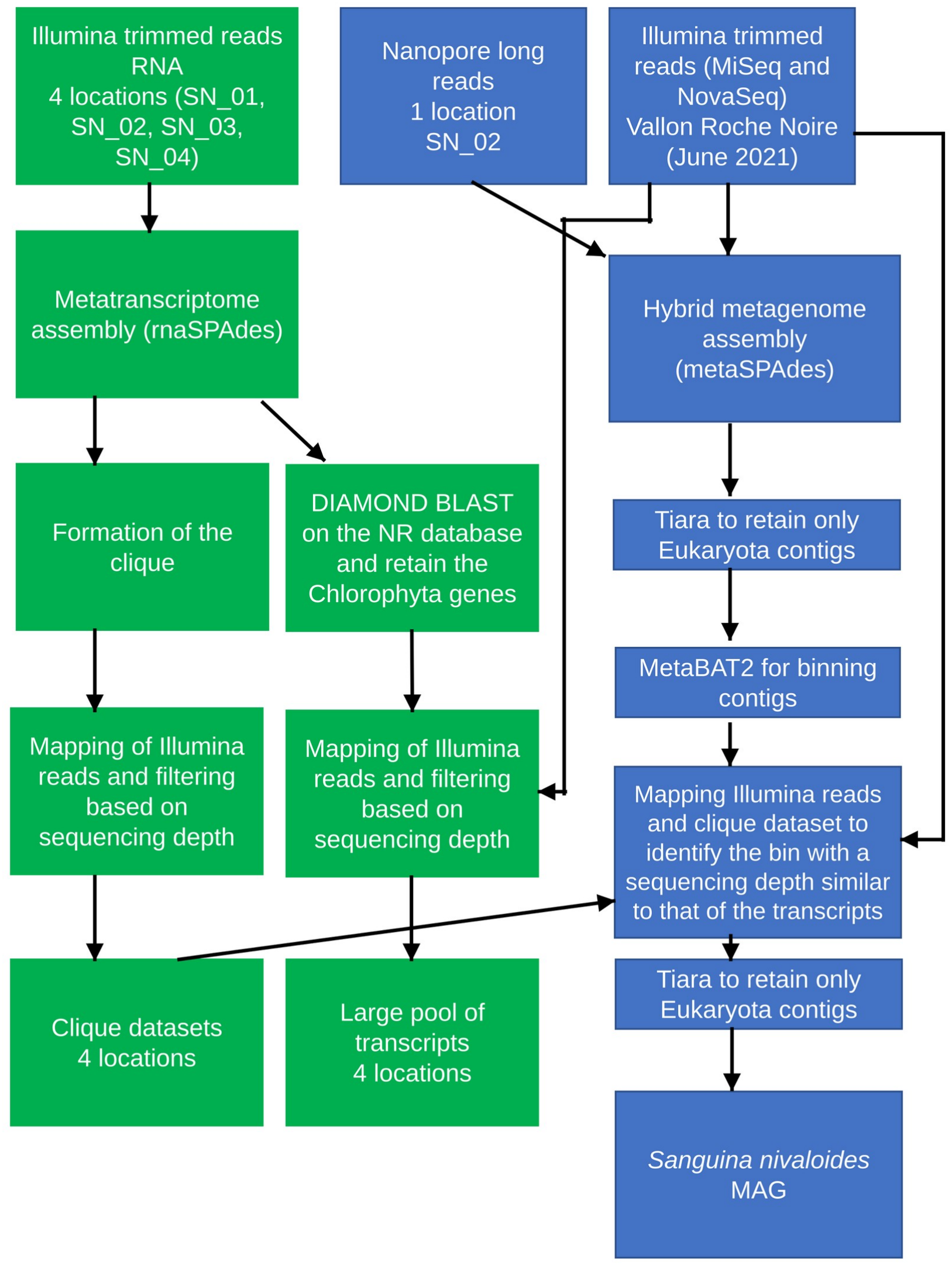
Overview of the metatranscriptomic and metagenomic bioinformatic pipelines. Red snow samples SN_01 to SN_04 were collected at four independent alpine locations (see Methods). The metatranscriptomic pipeline (left) comprised two parallel workflows: the consensus workflow (’clique’) retained only transcripts shared across all four sites and filtered by sequencing depth (8X–27X) and coverage (>80%) using the Illumina NovaSeq reads (SRR41892291); the large set workflow retained chlorophyte-assigned transcripts from each site independently based on best hits against the NR database. The metagenomic pipeline (right) followed a hybrid assembly approach, with successive filtering steps using Tiara (Karlicki et al., 2022) (eukaryotic sequence retention), MetaBAT2 (Kang et al., 2019) (binning by sequencing depth and nucleotide composition), transcript mapping, and a final Tiara-based refinement to obtain the *S. nivaloides* MAG. Arrows indicate the flow of data between steps; green boxes indicate the metatranscriptomic pipeline and blue boxes the metagenomic pipeline. MAG: metagenome-assembled genome.

**Supplementary Fig. 2.**
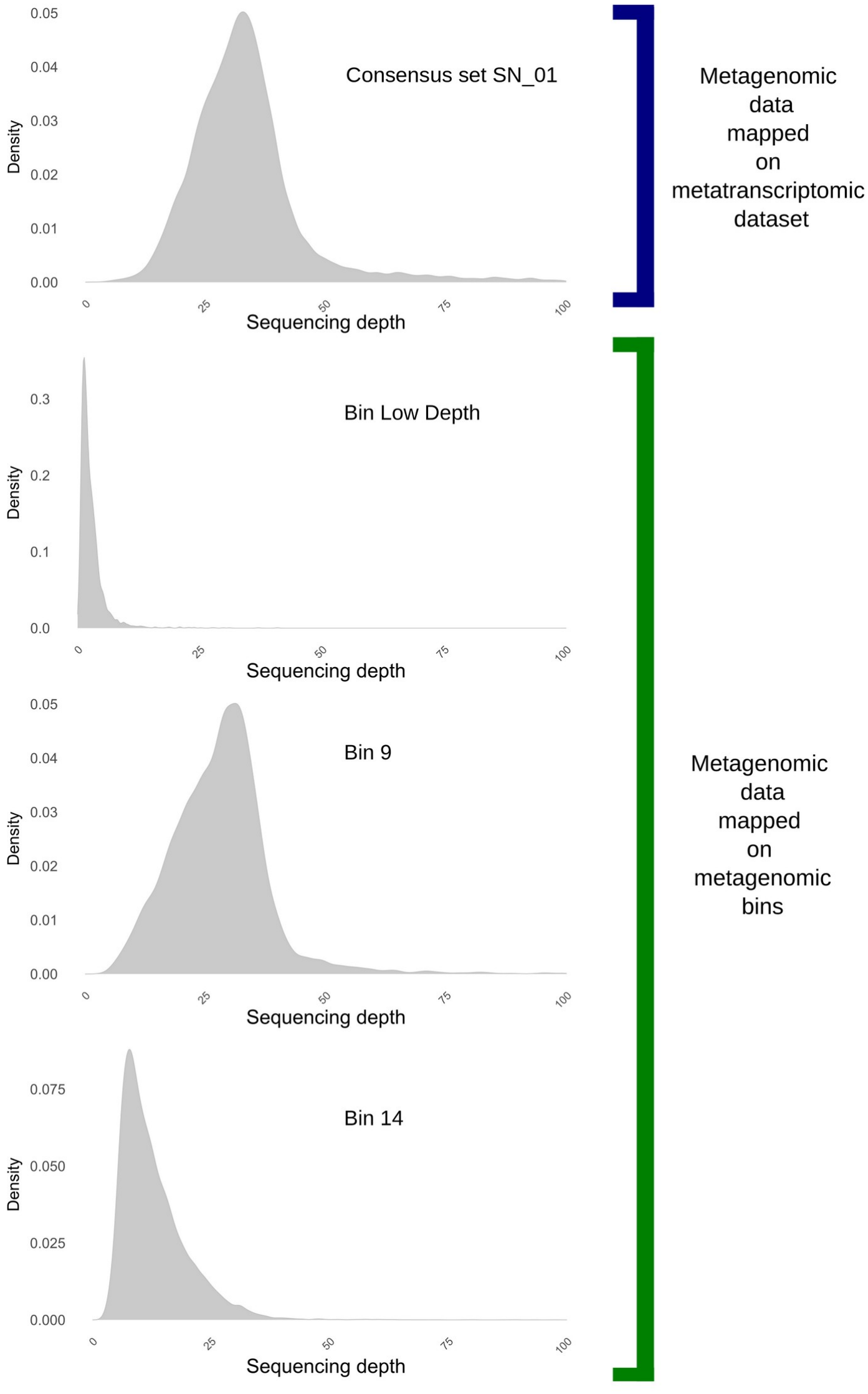
Sequencing depth of the consensus transcript set of the SN_01 (Vallon Roche Noire) red snow sample, and of three sets of contigs produced by MetaBAT2: the low-depth set, bin 9 and bin 14. Bin 9 and bin 14 are the two bins that received the largest numbers of transcripts of the large SN_01 set (Supplementary Table 3). The depth was calculated from the mapping of the Illumina MiSeq reads (SRR34023403). The mapping was done by BWA (Li and Durbin, 2009). The mean depth of each contig, calculated by samtools, is plotted. Bin 9 shows a sequencing depth distribution similar to that of the consensus transcript set of sample SN_01, which indicates that they derive from the same organism.

**Supplementary Fig. 3.**
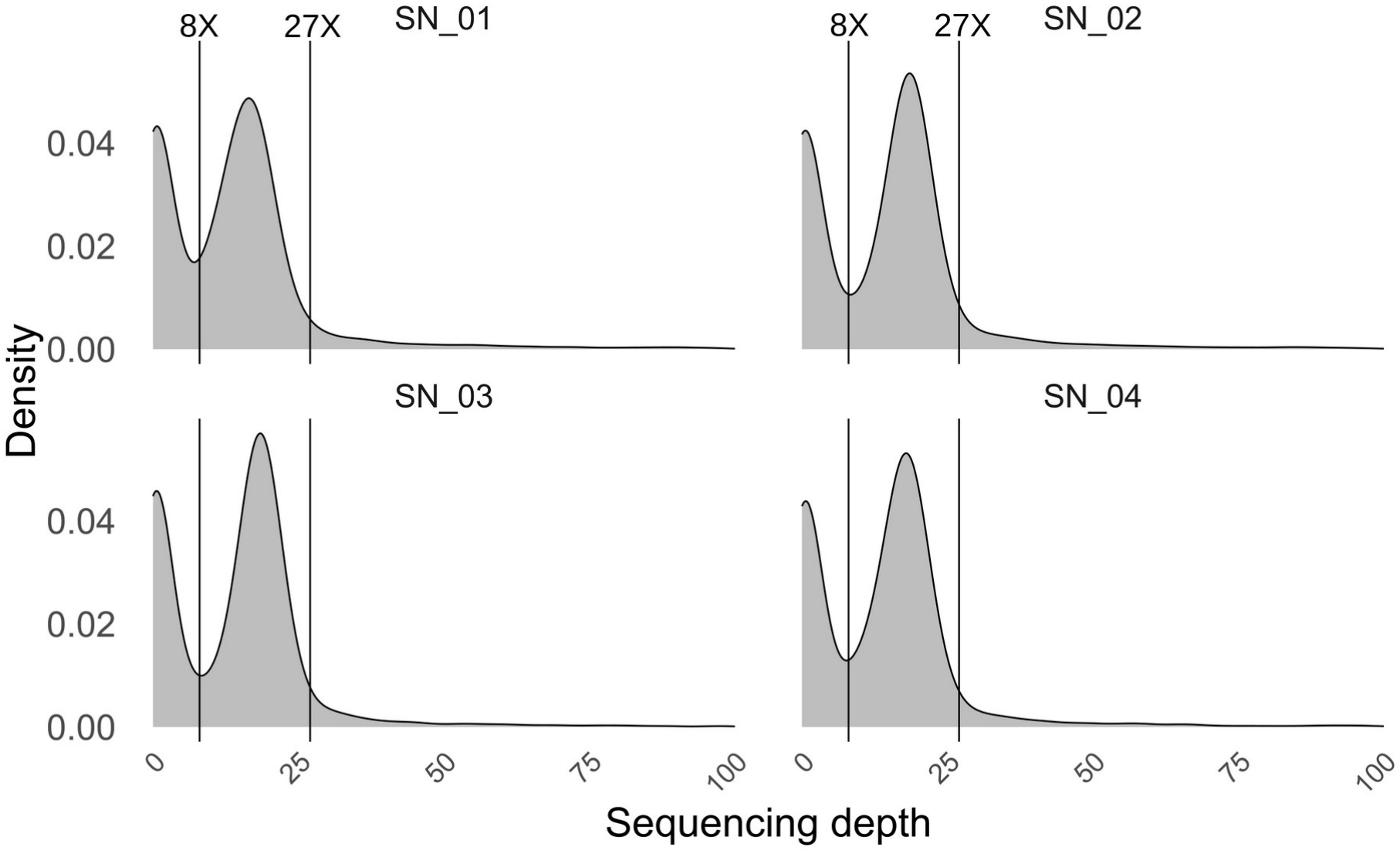
Sequencing depth of the consensus sets of transcripts of the four red snow samples, SN_01 to SN_04. The mapping was done by BWA (Li and Durbin, 2009) using the Illumina NovaSeq reads (SRR41892291) and the sequencing depth was computed by samtools (Li et al., 2009). Transcripts with a sequencing depth between 8X and 27X, as well as those with a sequencing depth higher than 27X for which *Sanguina* aurantia was the best match in the NR (non-redundant) database, as determined by DIAMOND (Buchfink et al., 2021), were selected.

**Supplementary Fig. 4.**
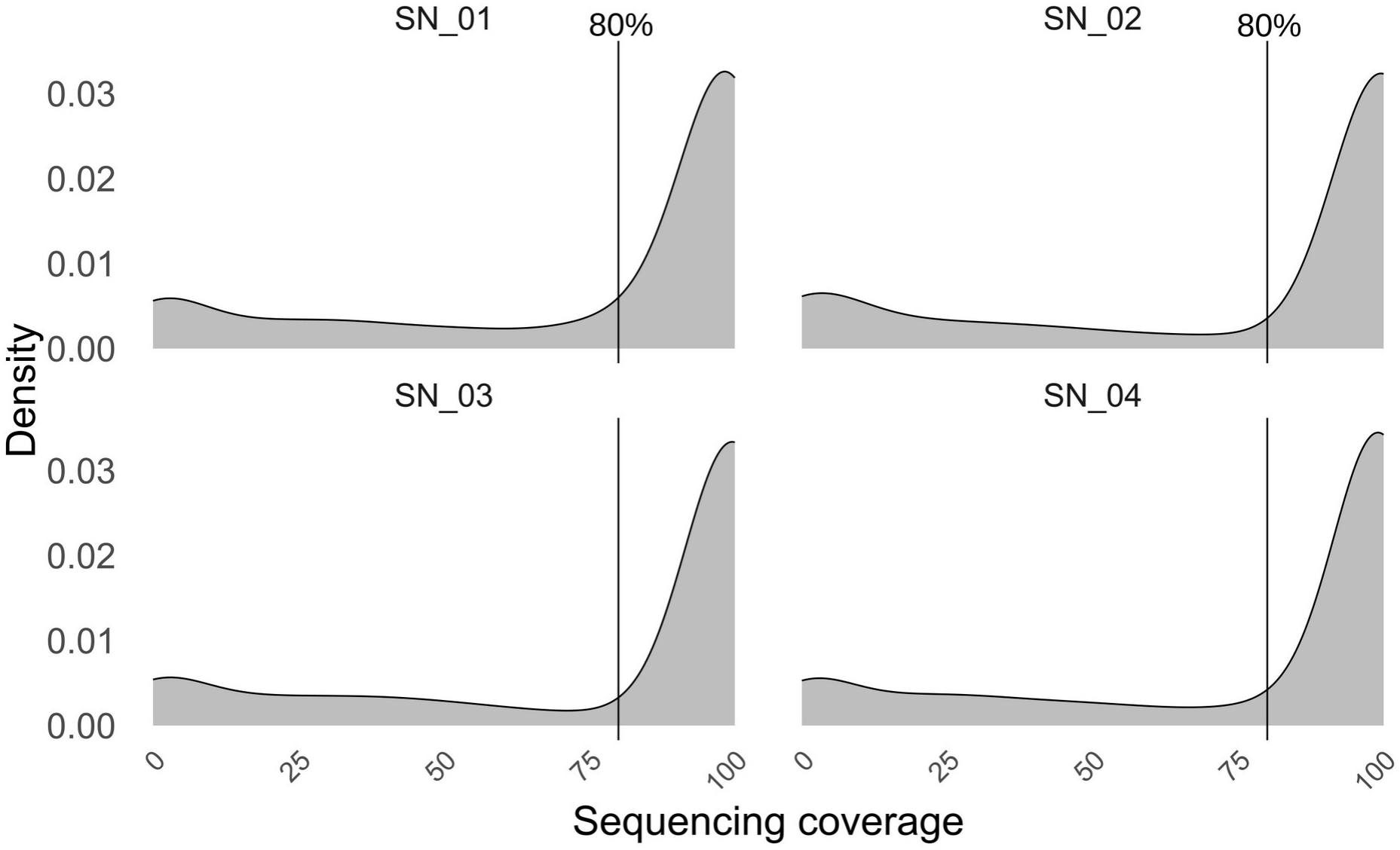
Sequencing coverage of the consensus sets of transcripts of the four red snow samples. The mapping was done by BWA (Li and Durbin, 2009) using the Illumina NovaSeq reads (SRR41892291) and the coverage was computed by samtools (Li et al., 2009). Transcripts with a coverage above 80% were retained.

**Supplementary Fig. 5.**
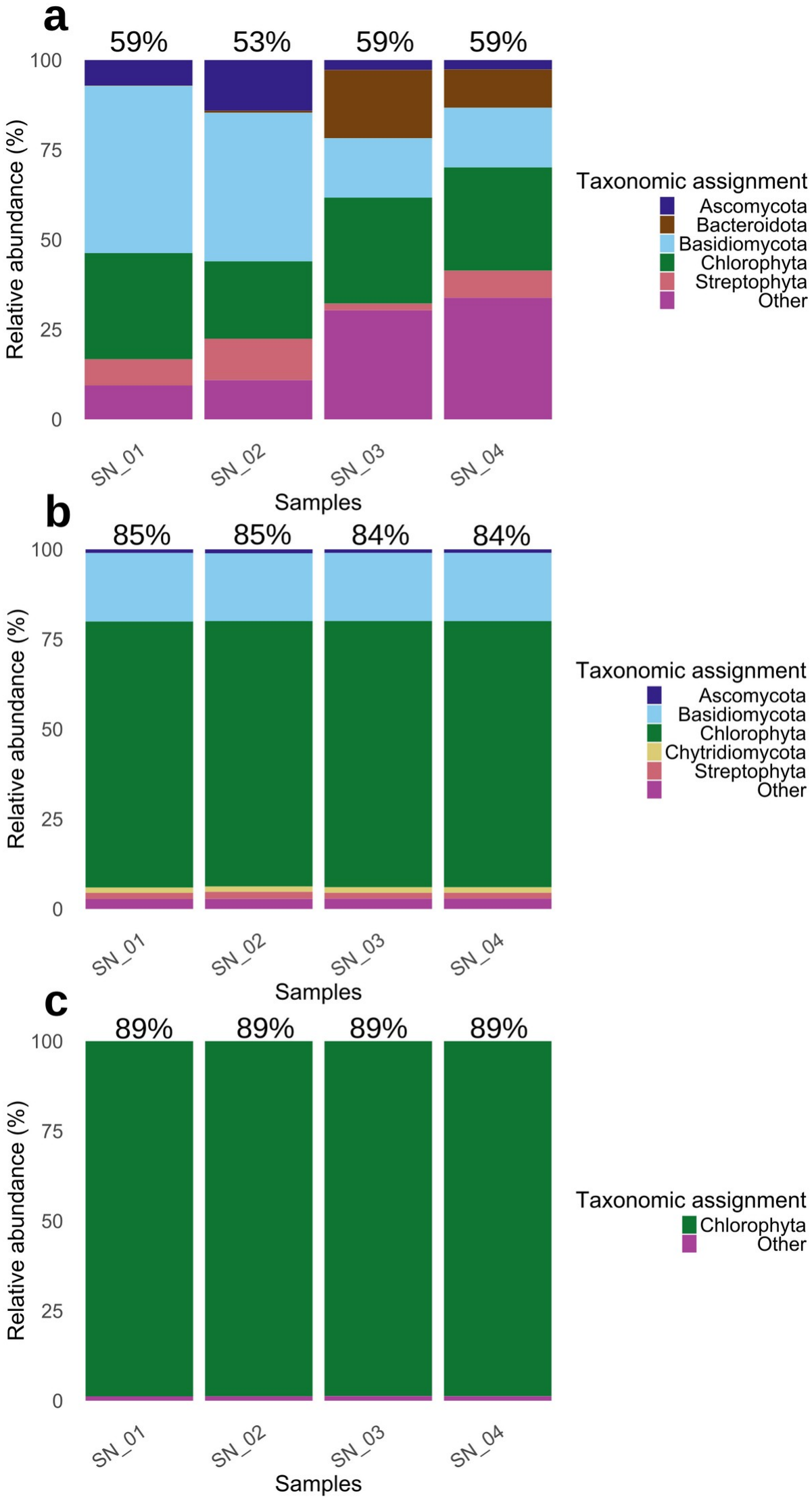
Taxonomic classification of the assembled transcripts at the different stages of the filtering process. **a** Taxonomic classifications were performed on all transcripts for which an ORF was predicted. **b** Taxonomic classifications were performed on all transcripts common to the four samples (clique). **c** Taxonomic classifications were performed on transcripts common to the four samples with a sequencing depth between 8X and 27X. The percentage indicated above each graph represents the percentage of the analysed dataset with a BLAST (Altschul et al., 1990) match in the NR database. Only the five most abundant clades are shown. All other clades are grouped under ‘Other’. The homogenisation of the composition in graphs **b** and **c** compared to graph **a** is a consequence of the selection of the transcripts shared by the four samples.

**Supplementary Fig. 6.**
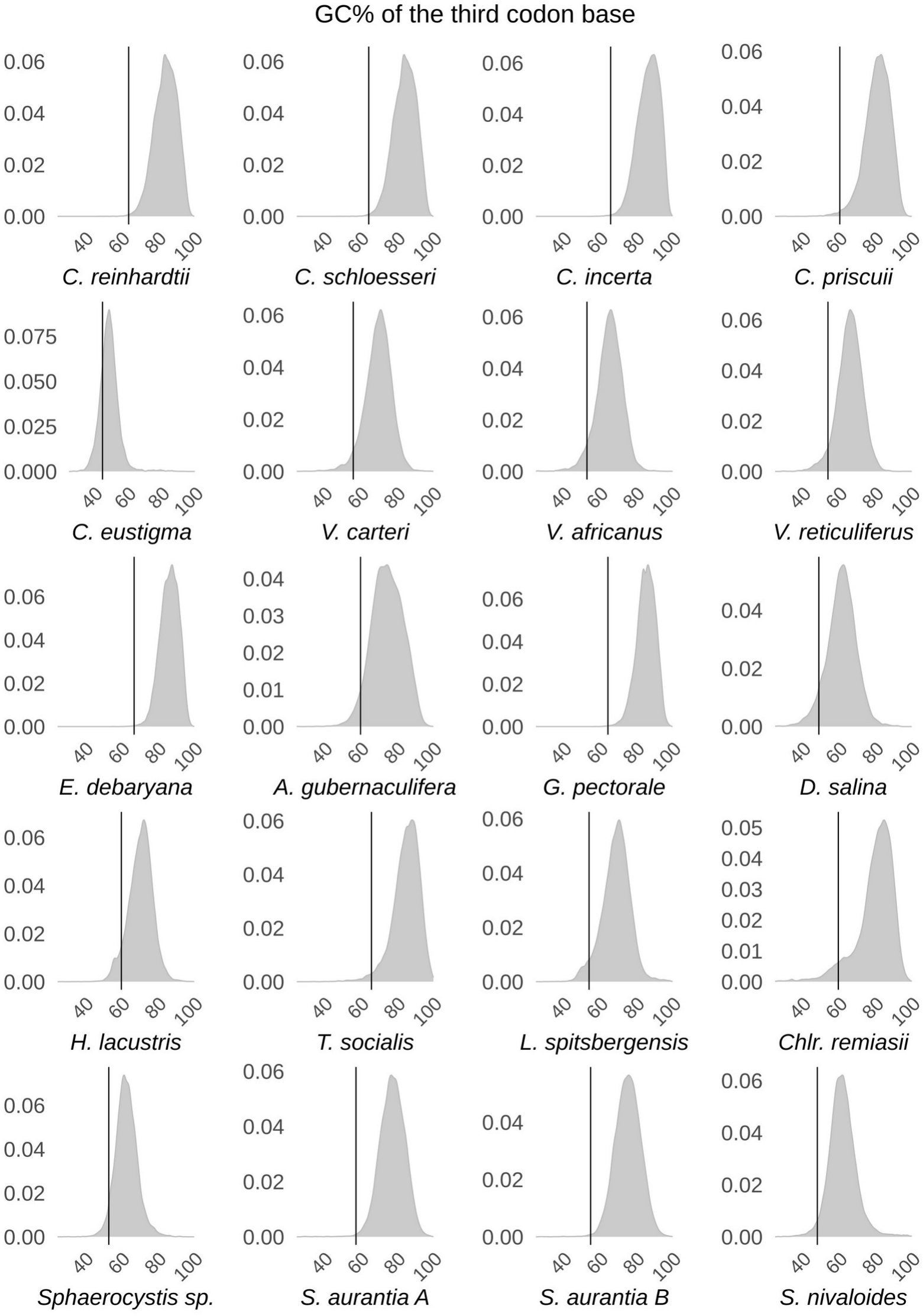
Distribution of the GC content at the third codon position (GC3%) in *Sanguina* and sequenced *Chlorophyceae* genomes. Each plot shows an estimate of the GC3% density for a species. GC3% values below 25% are not shown. The black bar represents the average GC percentage of the genome. Species names and data sources are provided in Supplementary Table 10.

**Supplementary Fig. 7.**
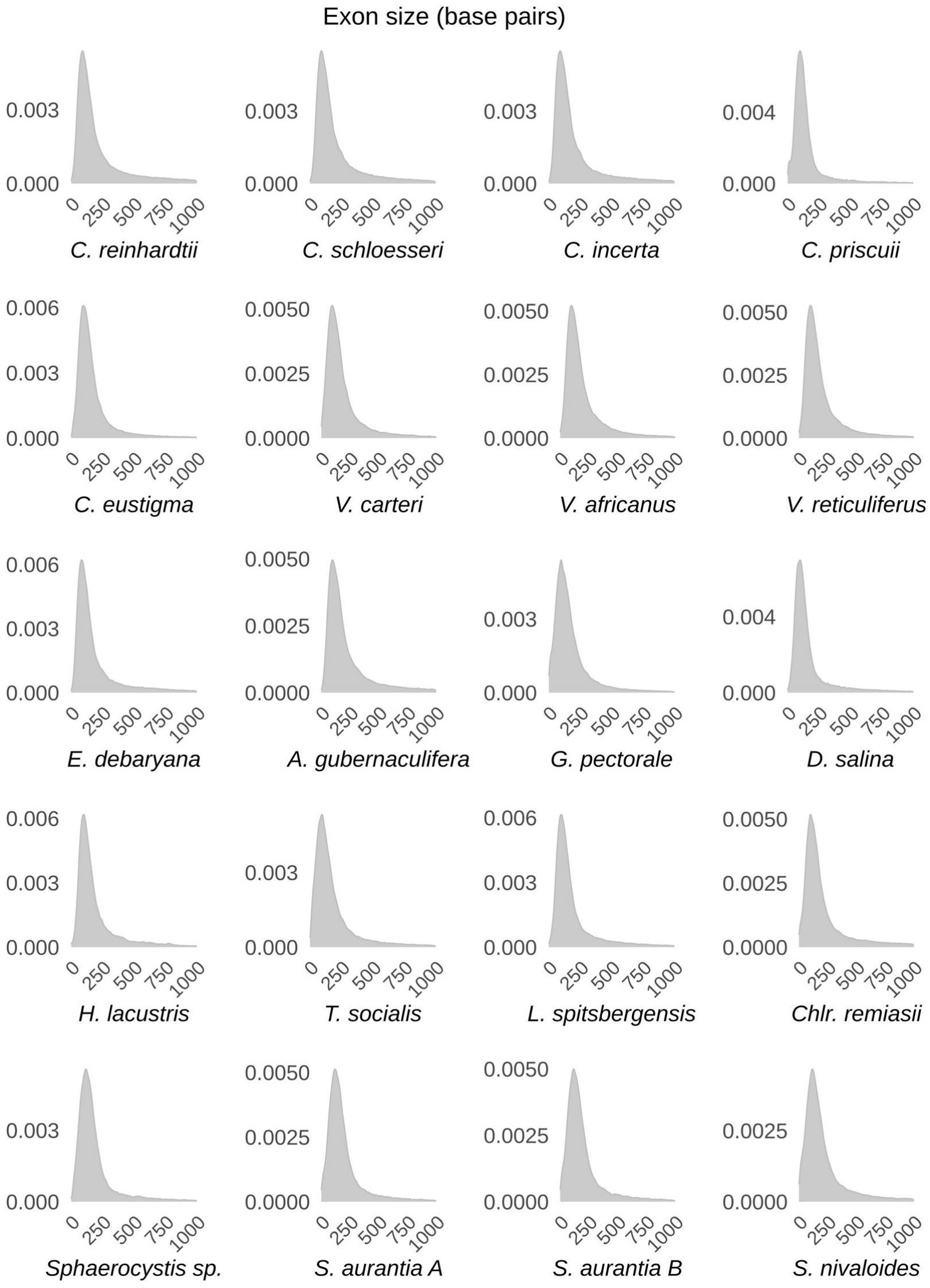
Distribution of exon sizes across *Chlorophyceae* genomes. Each panel shows a density estimate of exon lengths (in base pairs) for one species. Exons exceeding 1000 bp are not shown. Species names and data sources are provided in Supplementary Table 10.

**Supplementary Fig. 8.**
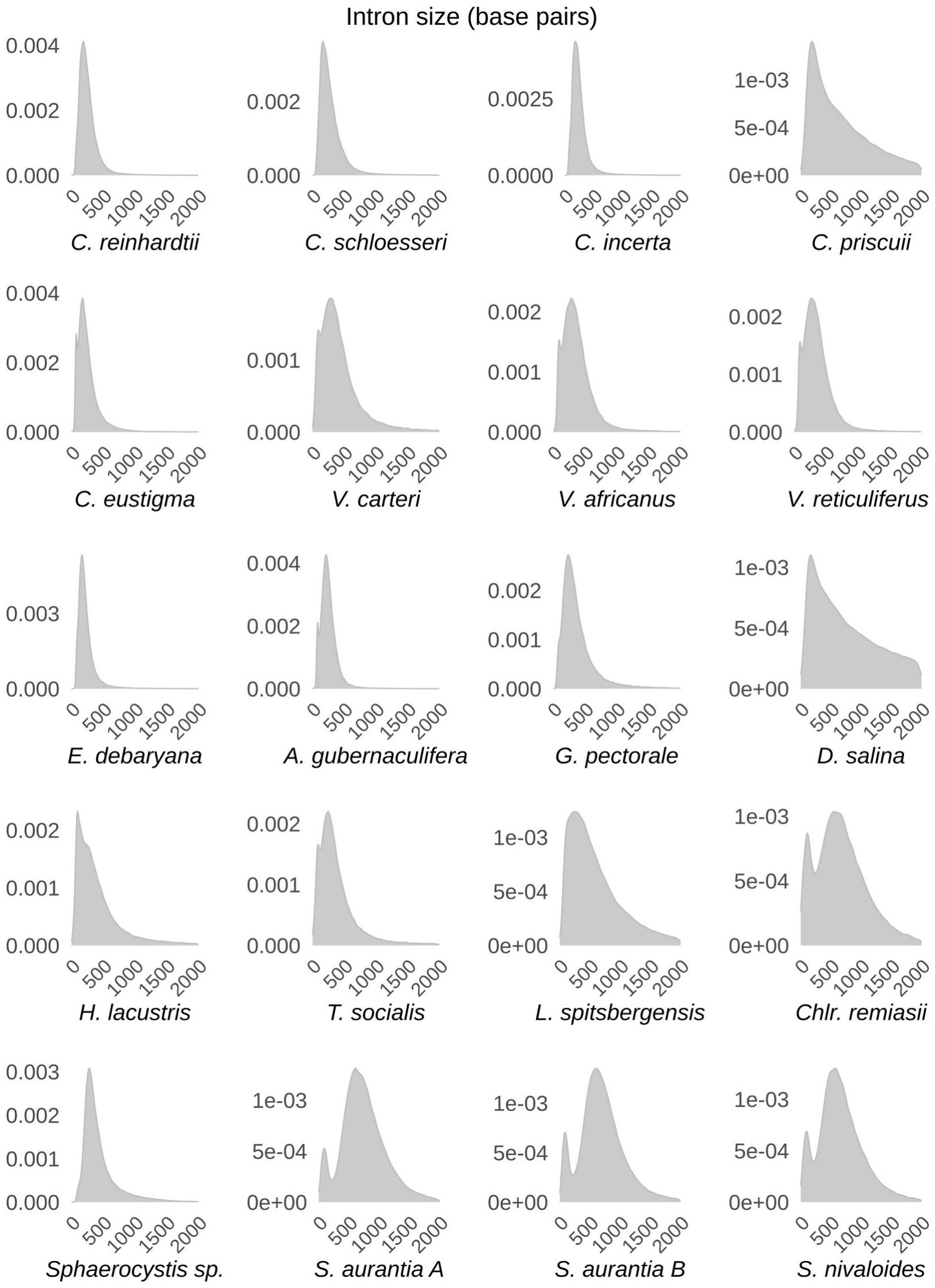
Distribution of intron sizes across *Chlorophyceae* genomes. Each panel shows a density estimate of intron lengths (in base pairs) for one species. Introns exceeding 2000 bp are not shown. Species names and data sources are provided in Supplementary Table 10. In *S. nivaloides*, *S. aurantia* and *Chlr. remiasii*, short introns form a first mode that is separated from a broad second mode centred near 500 bp. In the other species, most introns are shorter than 500 bp, and several species show a minor shoulder of short introns.

**Supplementary Fig. 9.**
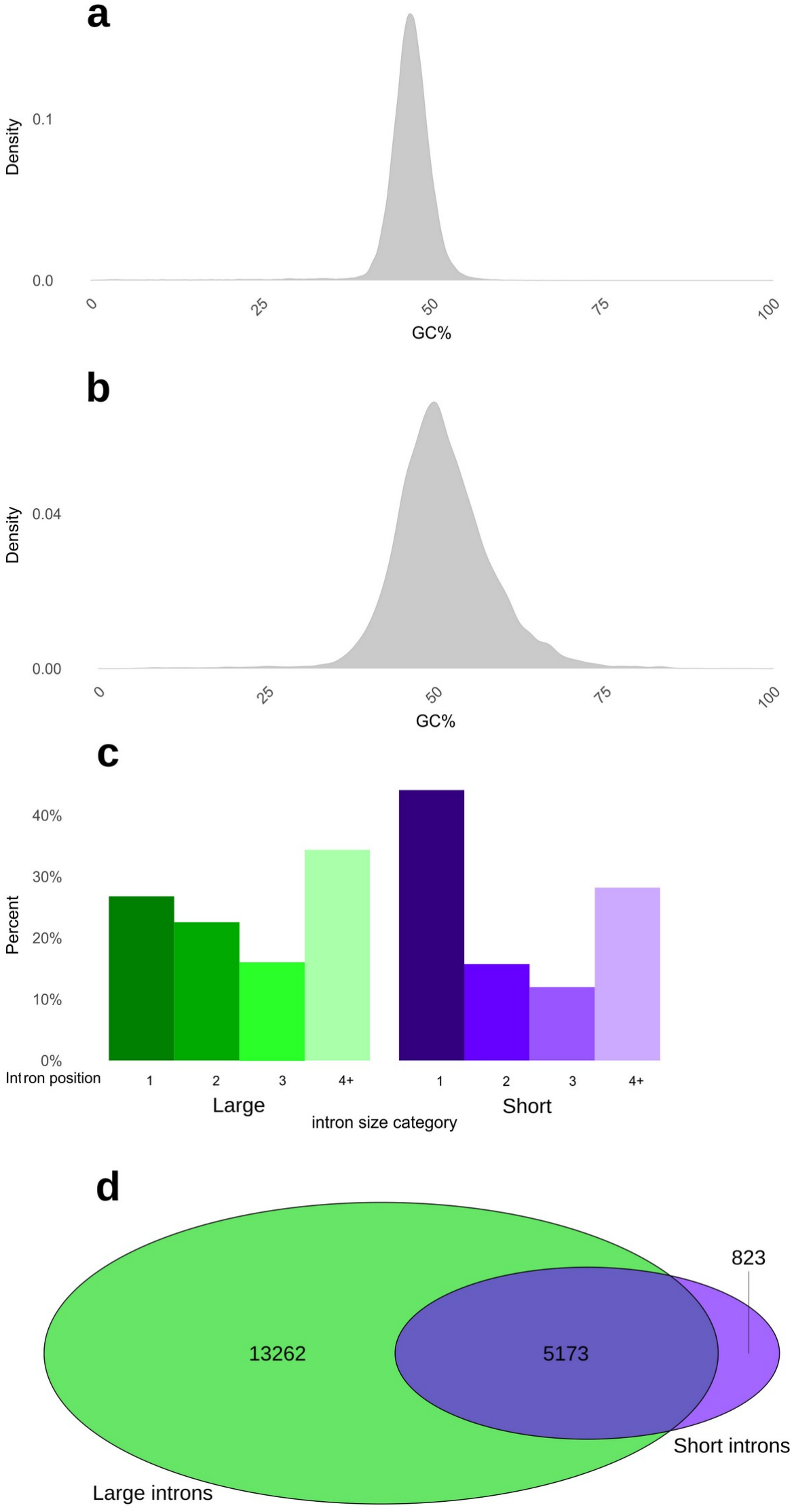
Characterisation of intron classes in *S. nivaloides*. Introns were classified as short (≤150 bp) or large (>150 bp) based on their length distribution (see Supplementary Fig. 8). **a** GC content distribution of short introns. **b** GC content distribution of large introns. **c** Distribution of large (left) and short (right) introns according to their position in the gene (first, second, third, or fourth and following introns). **d** Number of genes containing exclusively short introns, exclusively large introns, or a mixture of both classes.

**Supplementary Fig. 10.**
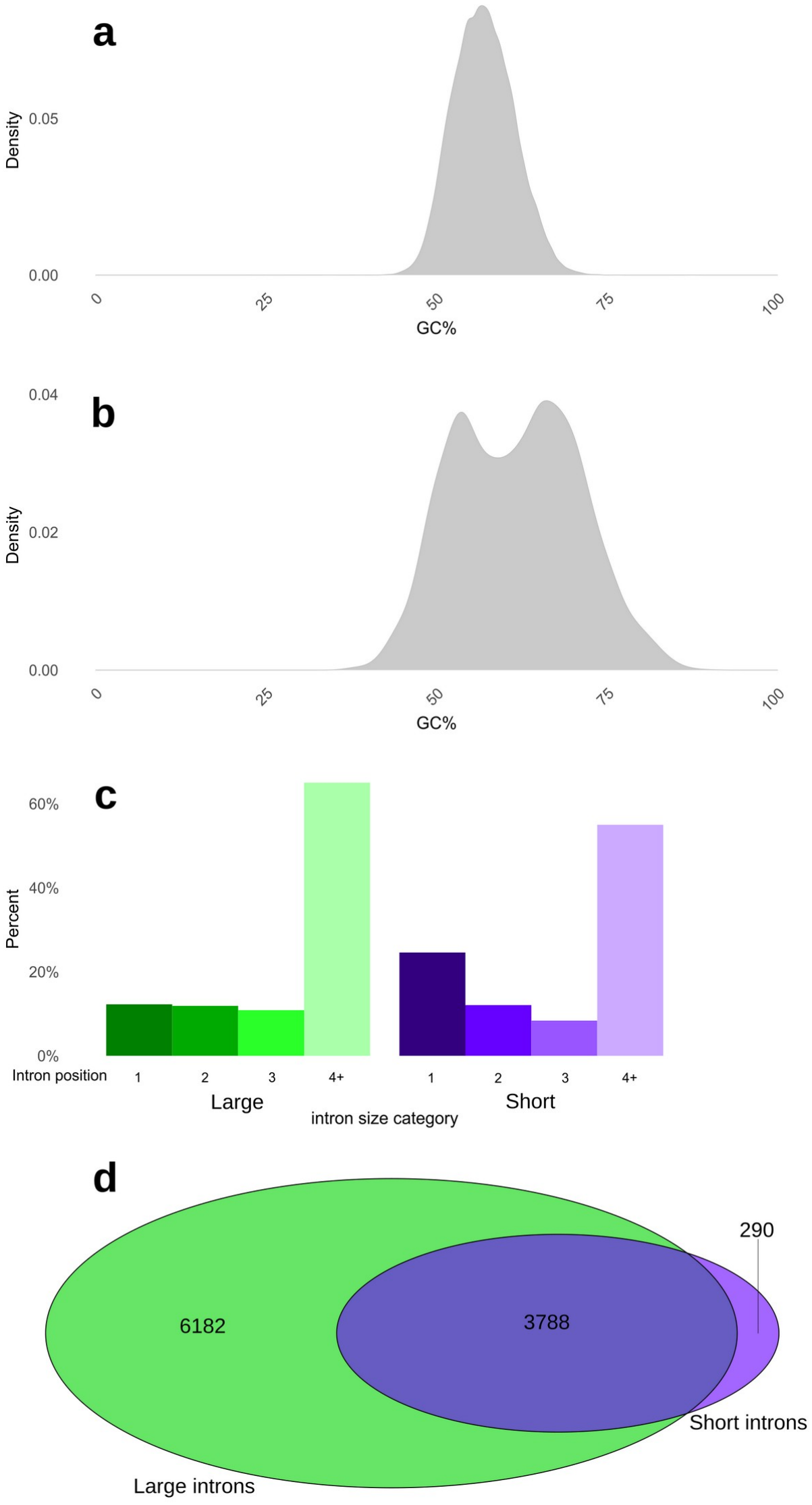
Characterisation of intron classes in *S. aurantia* isolate A (GCA_040746505.1). Introns were classified as short (≤150 bp) or large (>150 bp). **a** GC content distribution of short introns. **b** GC content distribution of large introns, showing a bimodal pattern with peaks at about 50–55% and 65–70% GC. **c** Distribution of large (left) and short (right) introns according to their position in the gene (first, second, third, or fourth and following introns). **d** Number of genes containing exclusively short introns, exclusively large introns, or a mixture of both classes.

**Supplementary Fig. 11.**
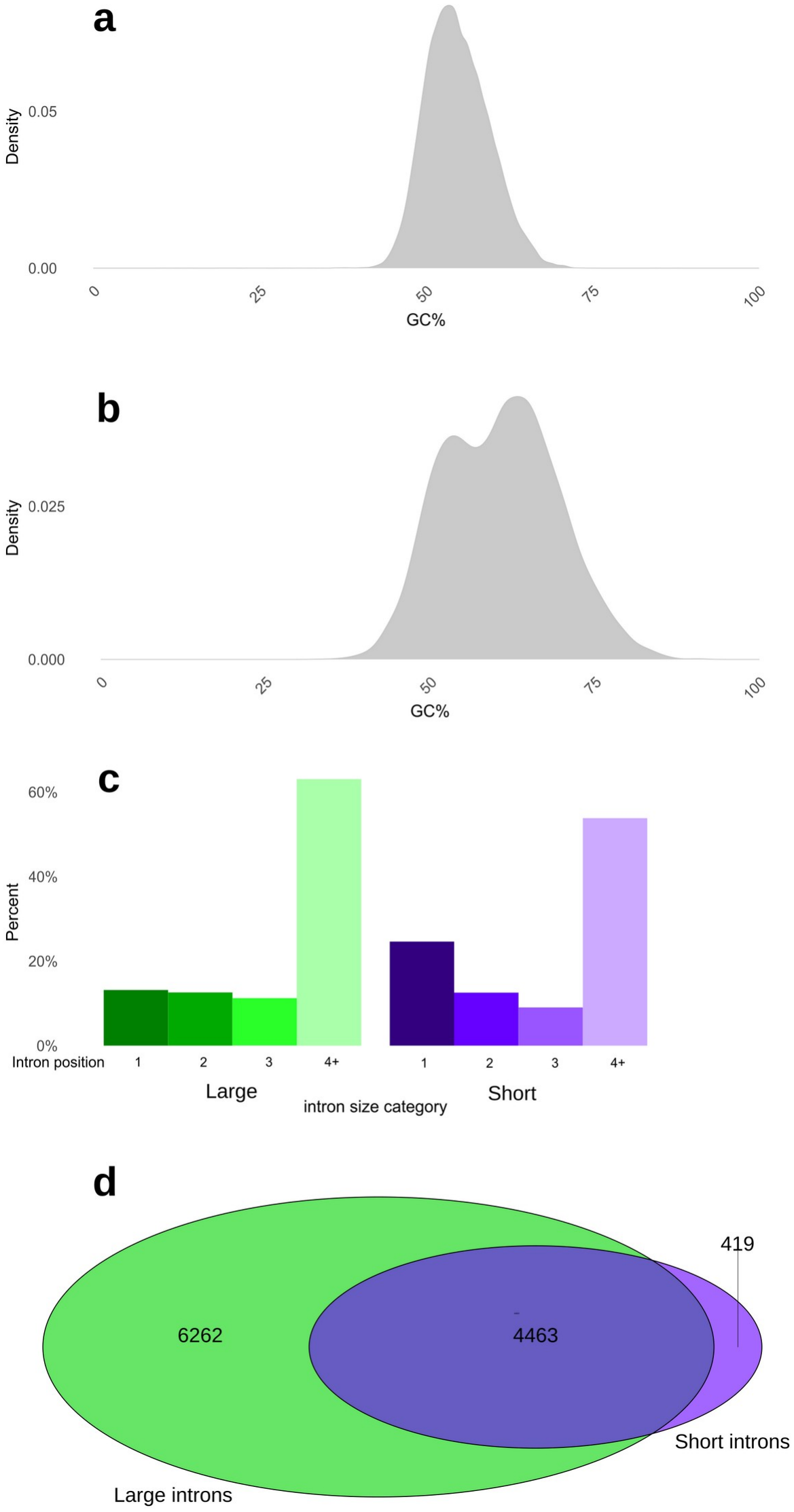
Characterisation of intron classes in *S. aurantia* isolate B (GCA_040746525.1). Introns were classified as short (≤150 bp) or large (>150 bp). **a** GC content distribution of short introns. **b** GC content distribution of large introns, showing a bimodal pattern with peaks at about 50–55% and 65–70% GC. **c** Distribution of large (left) and short (right) introns according to their position in the gene (first, second, third, or fourth and following introns). **d** Number of genes containing exclusively short introns, exclusively large introns, or a mixture of both classes.

**Supplementary Fig. 12.**
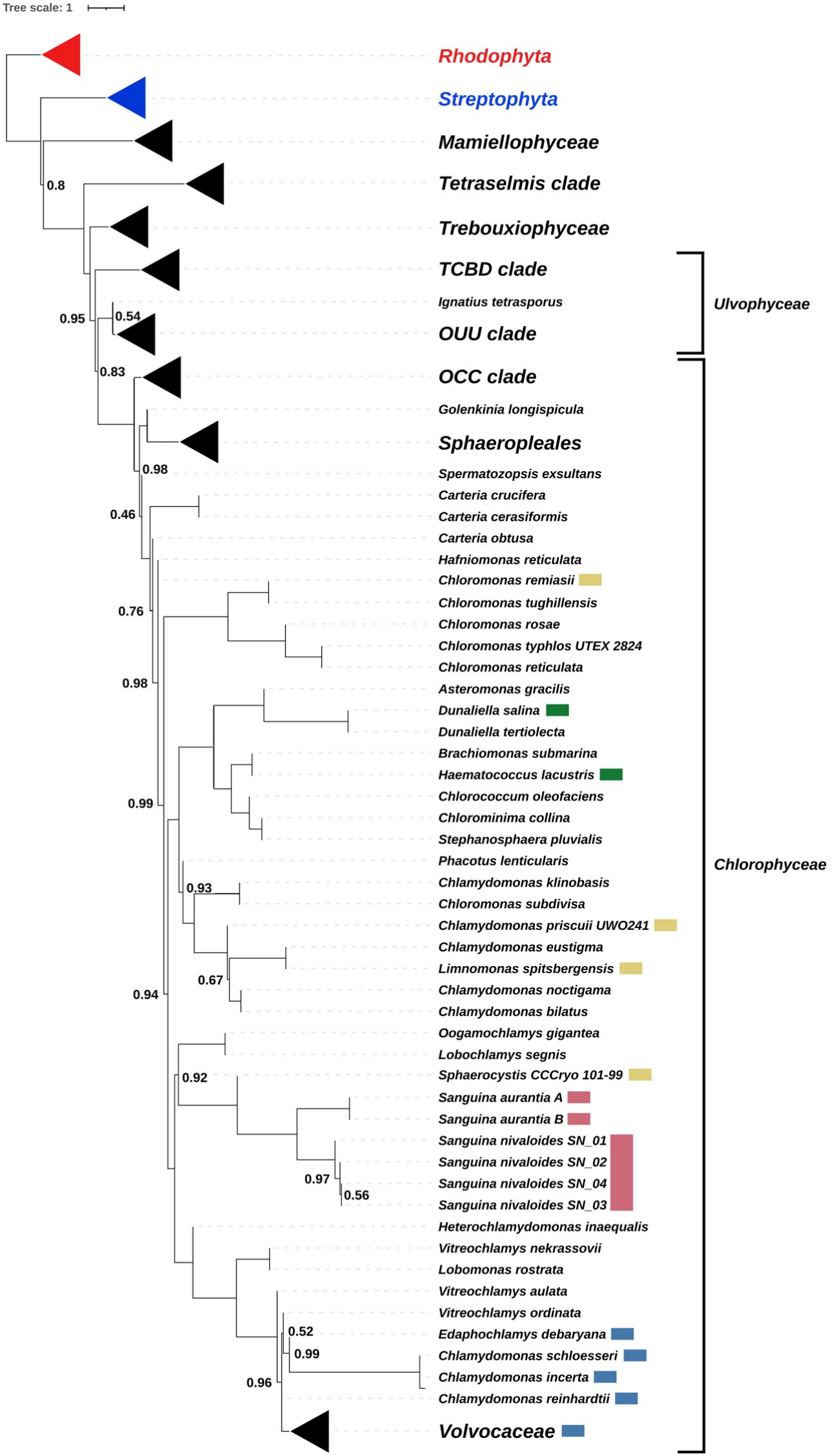
Phylogenomic analysis of sequenced species of the genus *Sanguina* within the Chlorophyceae, inferred with the coalescent-based method. The species tree was determined by ASTRAL (Zhang et al., 2018) from the 181 gene trees. Coloured rectangles indicate the groups of algae compared for amino acid composition: blue, mesophilic; pink, *Sanguina*; yellow, psychrotolerant; green, resistant to oxidative stress. The numbers on the branches are local posterior probabilities; only values below 1 are shown. Branch lengths are in coalescent units.

**Supplementary Fig. 13.**
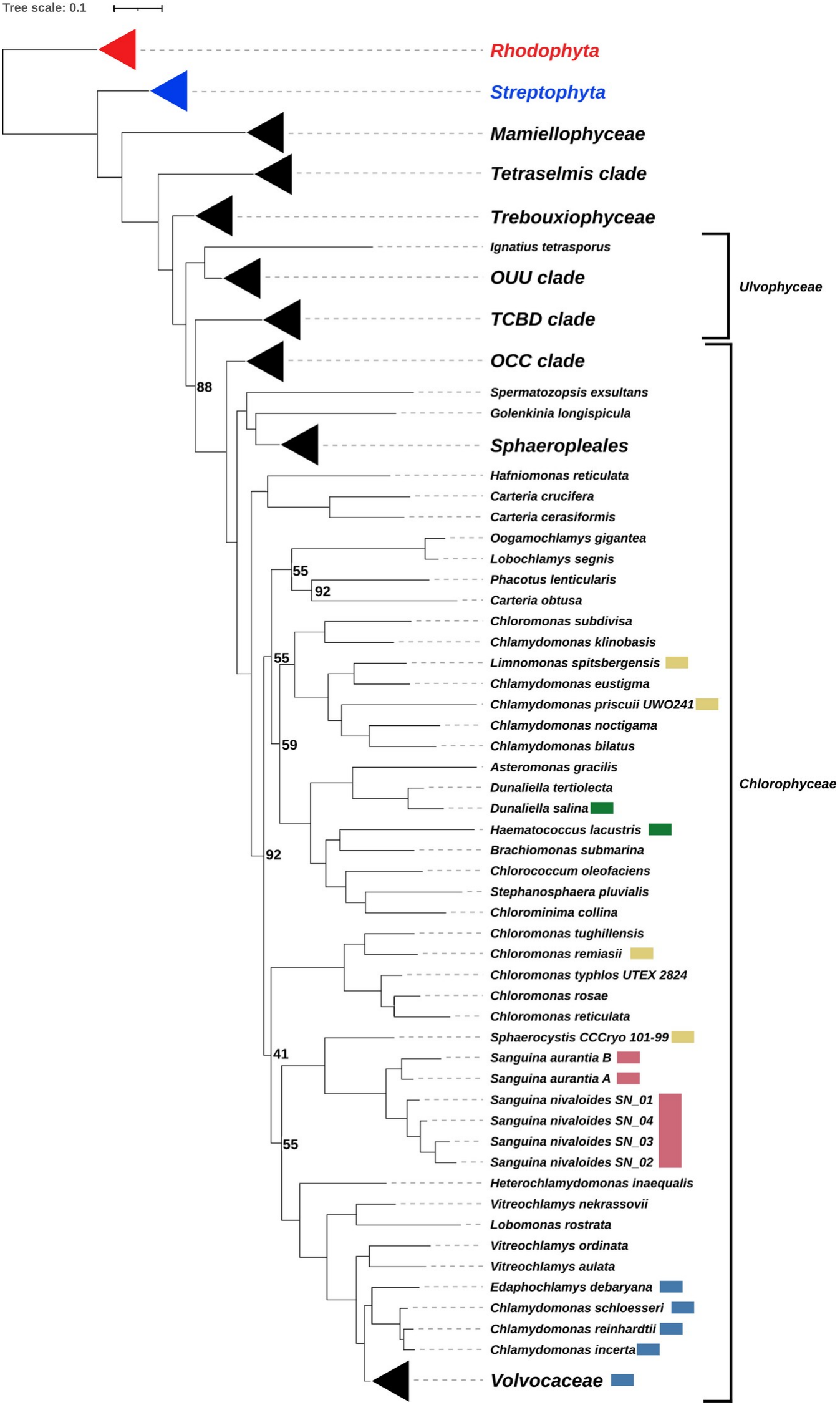
Phylogenomic analysis of *Sanguina* species within sequenced *Chlorophyceae* using a single substitution model (LG+F+R10). The tree is based on 181 concatenated genes and was inferred with IQ-TREE (Minh et al., 2020) by maximum likelihood. Coloured rectangles are as in Supplementary Fig. 12. Only ultra-fast bootstrap values below 100 are shown. Scale bar, 0.1 substitutions per site.

**Supplementary Fig. 14.**
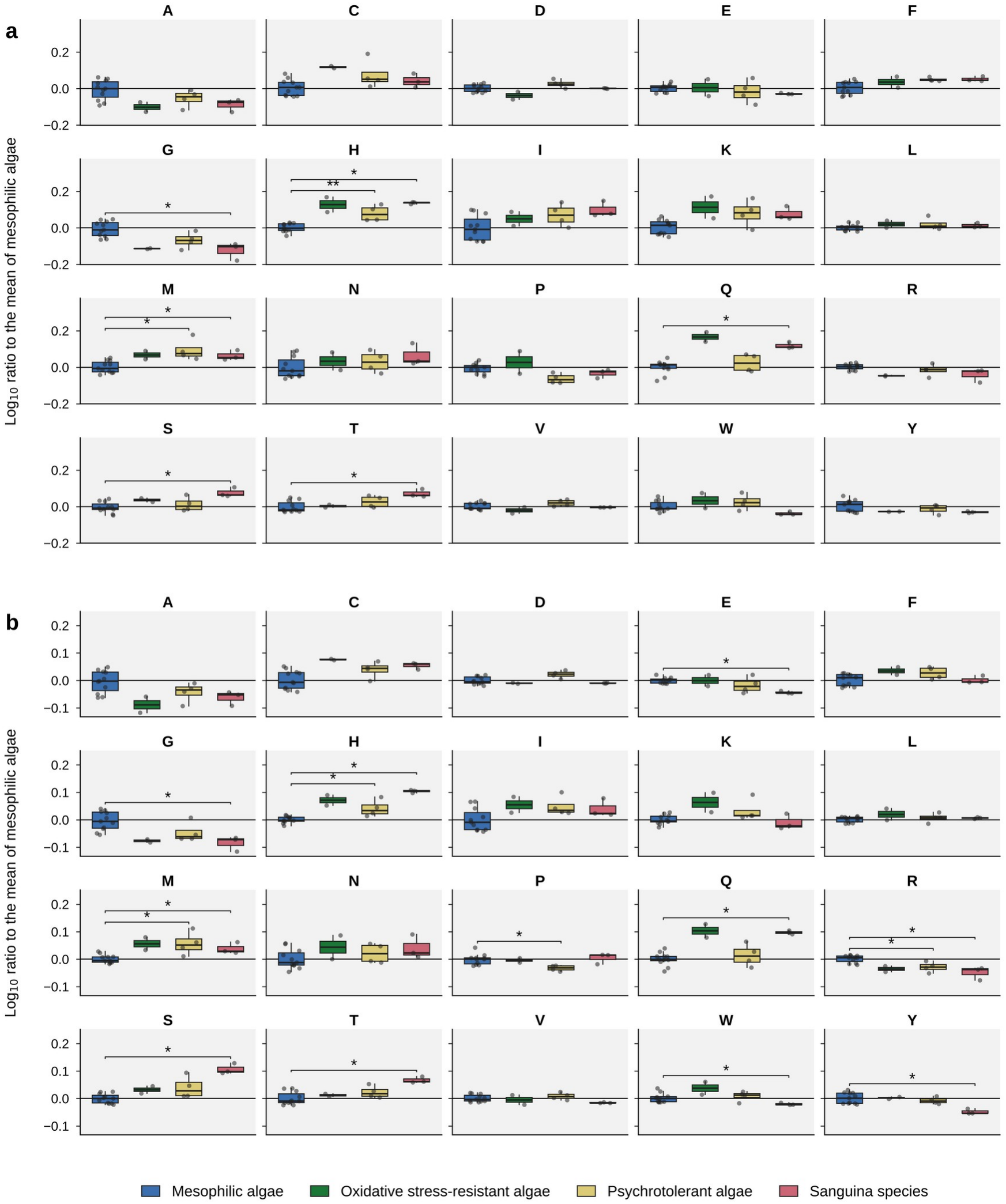
Comparison between the distribution of amino acid frequencies in *Sanguina*, and mesophilic, psychrotolerant and oxidative stress-resistant Chlorophyceae. **a** Amino acid frequencies calculated across the complete proteome of each species. **b** Amino acid frequencies calculated from proteins that are reciprocal best hits of the *S. nivaloides* reference set. Frequencies were normalised based on values in mesophilic algae. Boxes show the median and the interquartile range, and dots show individual species (11 mesophilic, 2 oxidative stress-resistant, 4 psychrotolerant and 3 *Sanguina* datasets). Groups were compared two by two with the exact two-sided Wilcoxon rank-sum test, with Benjamini–Hochberg correction over the six comparisons made for each amino acid. Only the differences with mesophilic algae are shown: *, adjusted p < 0.05; **, adjusted p < 0.01. No difference remains significant when the correction is extended to the 20 amino acids. All p values are given in the source data of the figure.

**Supplementary Fig. 15.**
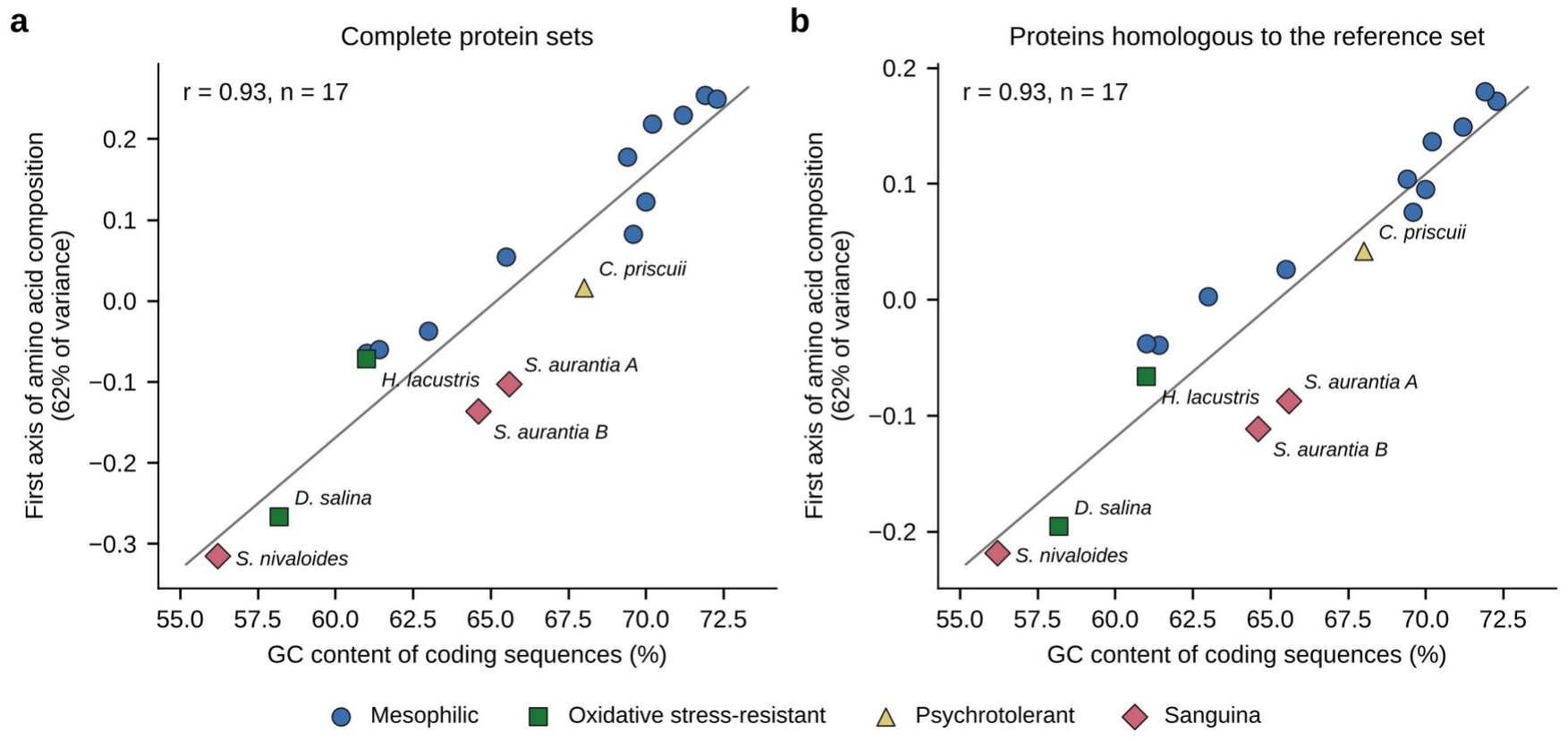
Amino acid composition and GC content of coding sequences in 17 datasets of Chlorophyceae. The first axis of a principal component analysis of the frequencies of the 20 amino acids is plotted against the GC content of coding sequences. **a** Complete protein sets. **b** Proteins homologous to those of the *S. nivaloides* reference set. The line is the linear regression over the 17 datasets. The value of *S. nivaloides* is calculated from the transcripts of the reference set.

**Supplementary Fig. 16.**
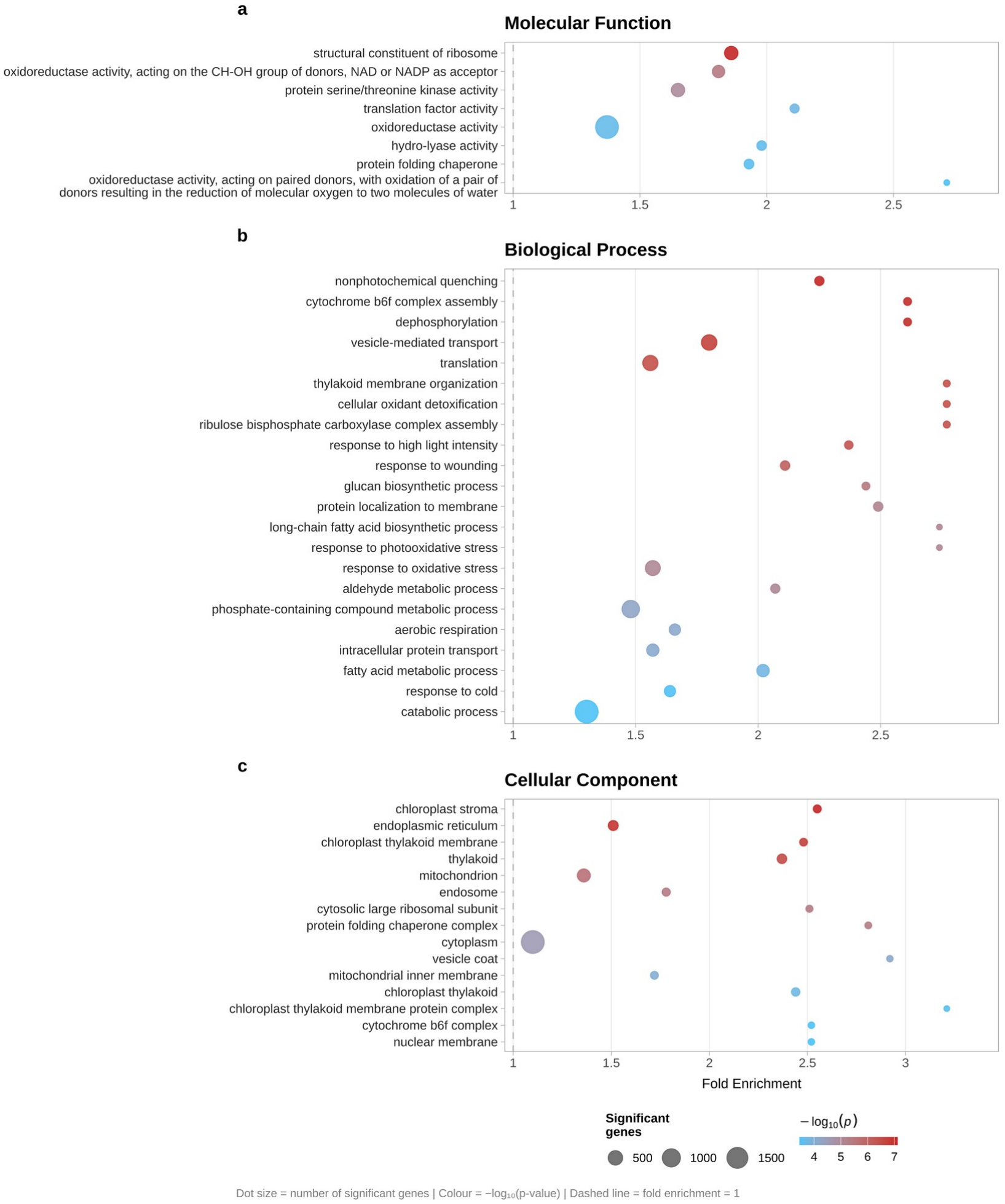
Selected Gene Ontology (GO) terms from *S. nivaloides* genes expressed in cysts, overrepresented compared to the complete proteome of *S. aurantia* isolate B (GCA_040746525.1) used as background. Fisher’s exact test with elim algorithm, p < 0.05. GO terms associated with molecular function (**a**), biological processes (**b**) and cellular components (**c**). The x axis gives the fold enrichment relative to the background, and the dashed line marks a fold enrichment of 1. Dot size represents the number of significant genes; colour indicates the −log₁₀(p-value).

**Supplementary Fig. 17.**
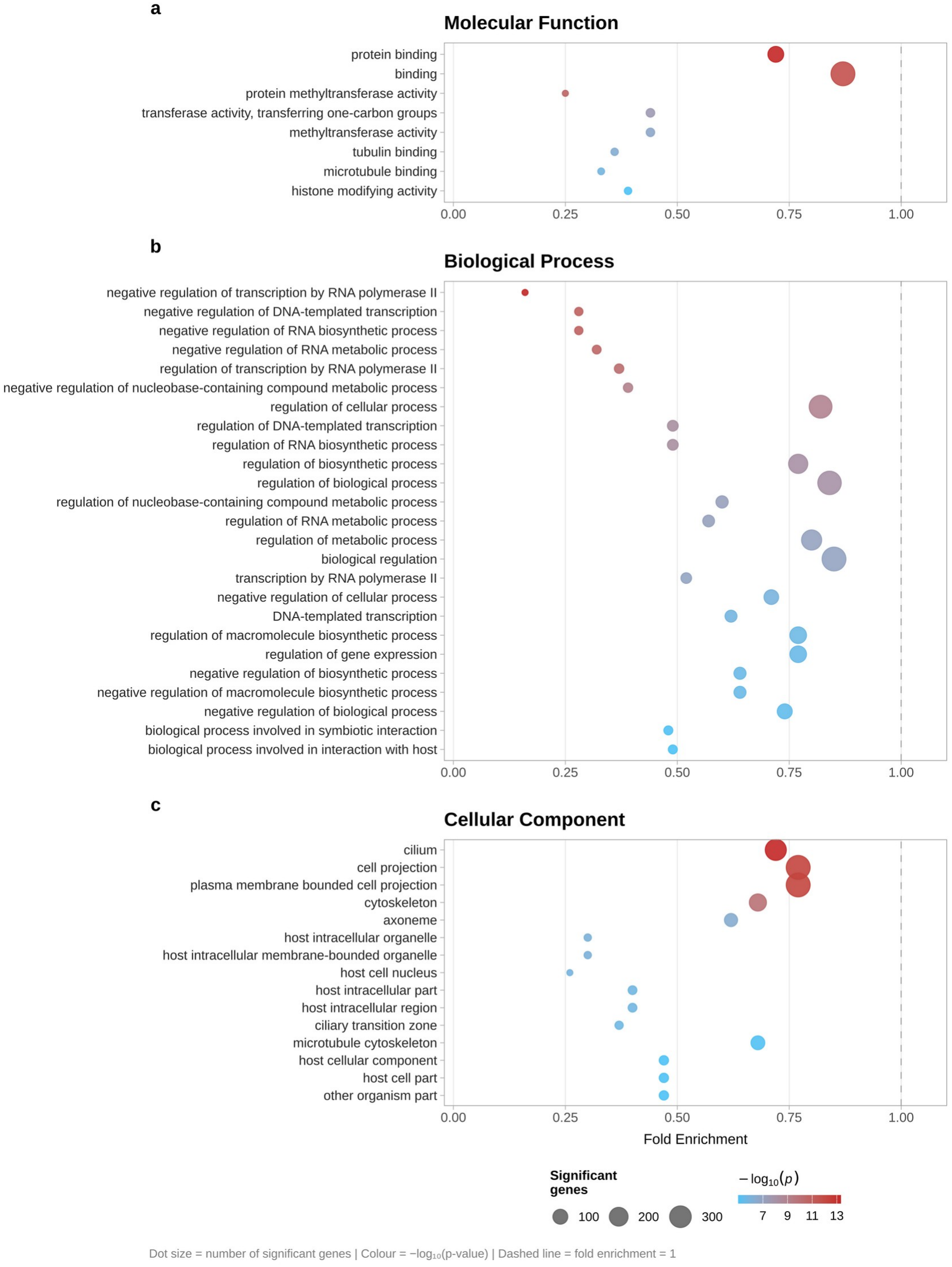
Gene Ontology (GO) terms underrepresented in *S. nivaloides* genes expressed in snow, relative to the complete proteome of *S. aurantia* isolate B (GCA_040746525.1) used as reference background. One-sided Fisher’s exact test for underrepresentation with elim algorithm, p < 0.05. GO terms associated with molecular function (**a**), biological processes (**b**), and cellular components (**c**). The x axis gives the fold enrichment relative to the background, and the dashed line marks a fold enrichment of 1. Dot size represents the number of significant genes; colour indicates the −log₁₀(p-value).

**Supplementary Fig. 18.**
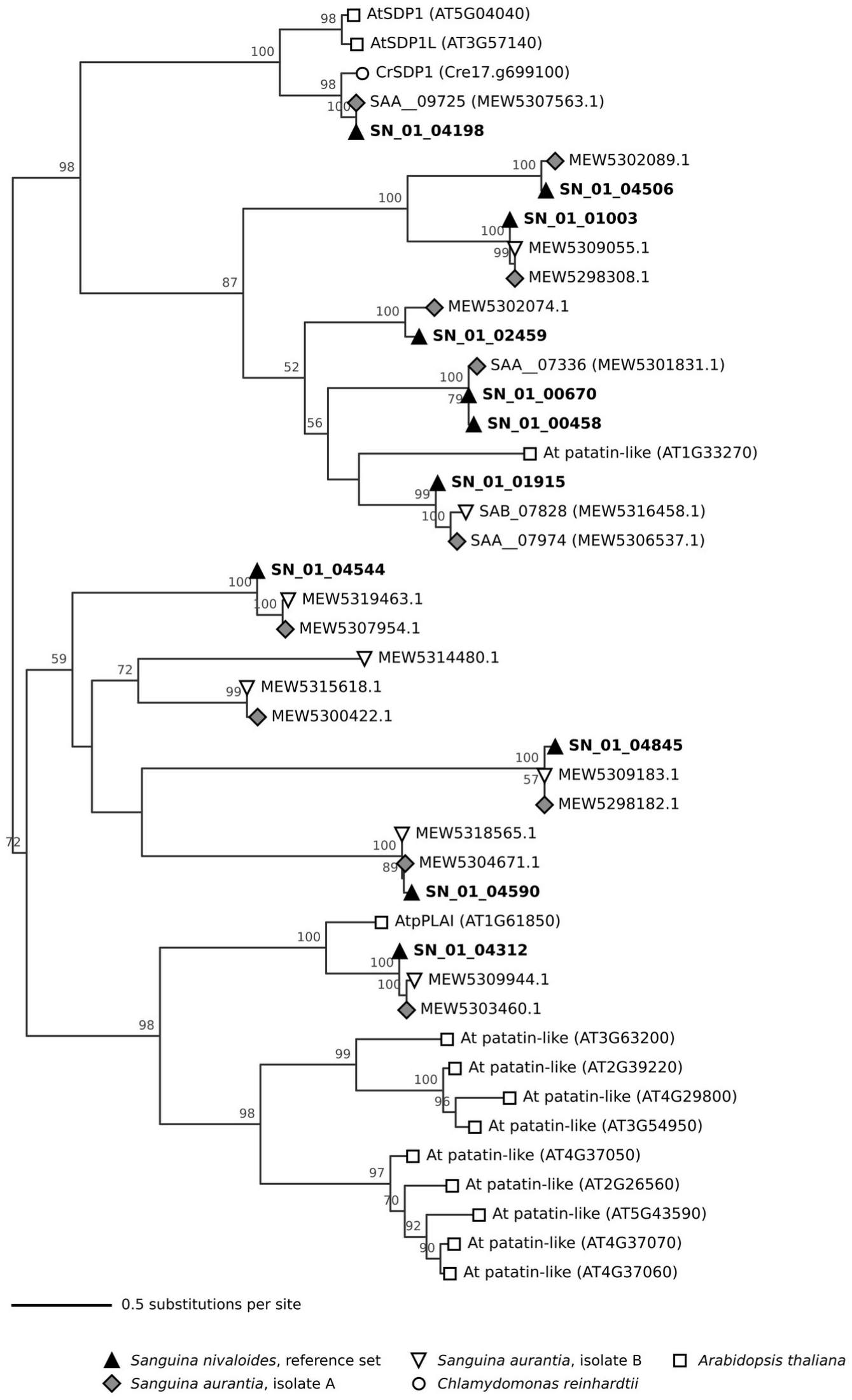
Phylogeny of the patatin-domain lipases (Pfam PF01734; 44 sequences, 130 aligned positions, model LG+G4). Maximum-likelihood tree (IQ-TREE 2); ultrafast bootstrap supports of 50 or higher are shown at nodes. The tree is unrooted and drawn with midpoint rooting. Sequences of *S. nivaloides* are in bold; those of *S. aurantia* carry their GenBank accession, preceded by the identifier used in Supplementary Data 2 when available. Methods are given in Phylogeny of lipid gene families, and sequences, alignments and reciprocal searches in Supplementary Data 3.

**Supplementary Fig. 19.**
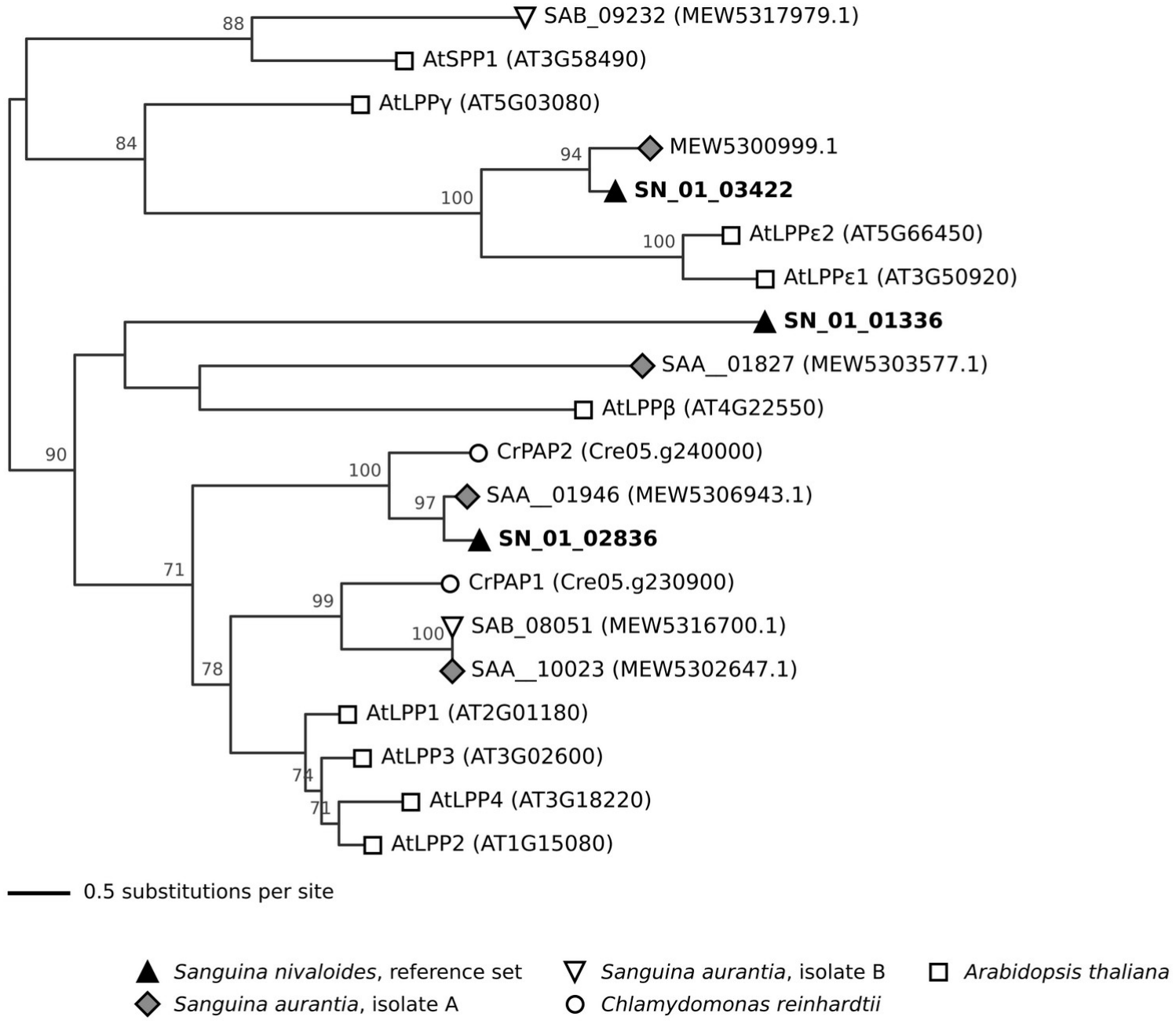
Phylogeny of the type 2 phosphatidate phosphatases (Pfam PF01569; 20 sequences, 300 aligned positions, model LG+F+I+R3). Maximum-likelihood tree (IQ-TREE 2); ultrafast bootstrap supports of 50 or higher are shown at nodes. The tree is unrooted and drawn with midpoint rooting. Sequences of *S. nivaloides* are in bold; those of *S. aurantia* carry their GenBank accession, preceded by the identifier used in Supplementary Data 2 when available. Methods are given in Phylogeny of lipid gene families, and sequences, alignments and reciprocal searches in Supplementary Data 3.

**Supplementary Fig. 20.**
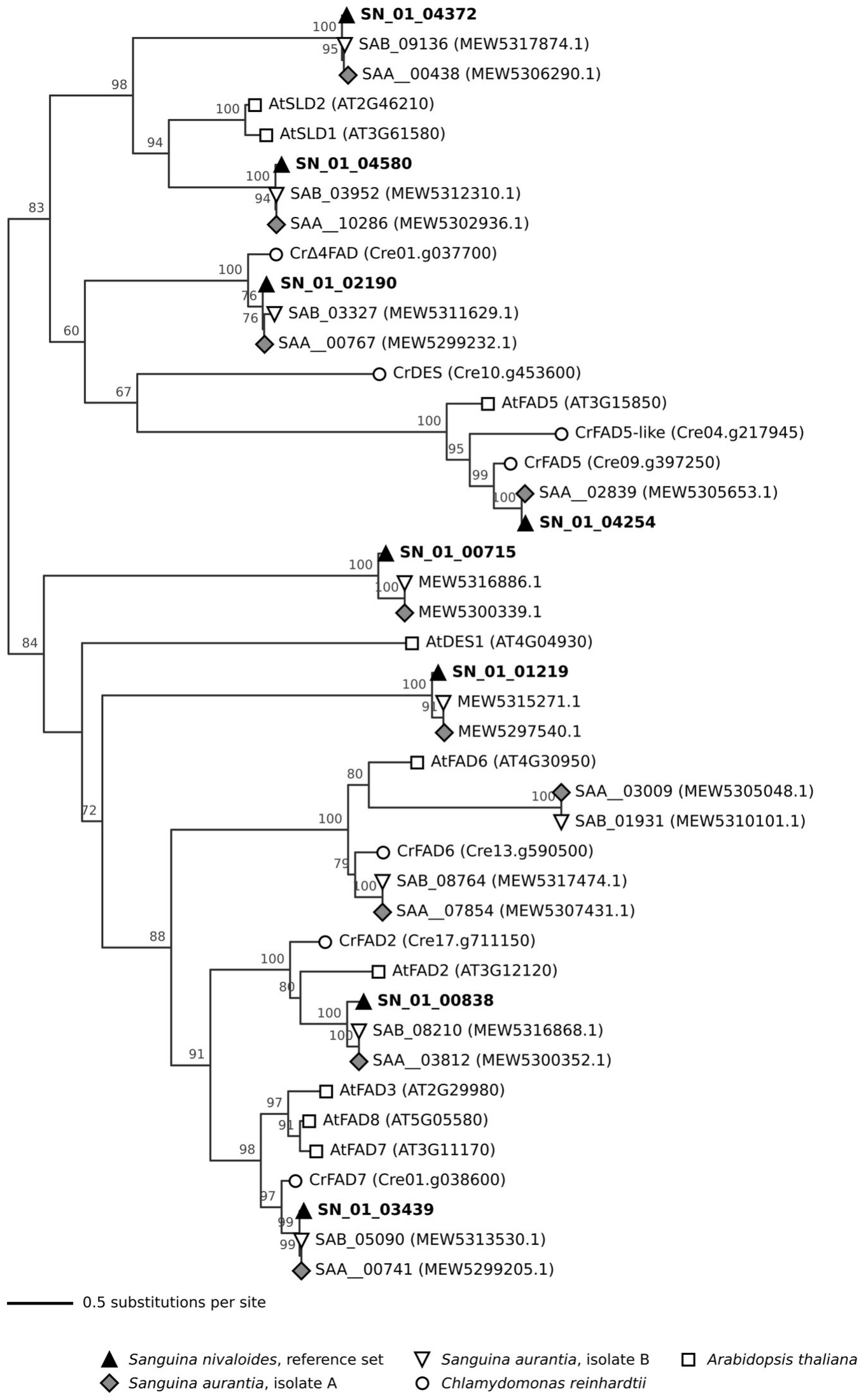
Phylogeny of the membrane-bound fatty acid desaturases (Pfam PF00487; 43 sequences, 333 aligned positions, model LG+F+I+R4). Maximum-likelihood tree (IQ-TREE 2); ultrafast bootstrap supports of 50 or higher are shown at nodes. The tree is unrooted and drawn with midpoint rooting. Sequences of *S. nivaloides* are in bold; those of *S. aurantia* carry their GenBank accession, preceded by the identifier used in Supplementary Data 2 when available. Methods are given in Phylogeny of lipid gene families, and sequences, alignments and reciprocal searches in Supplementary Data 3. SN_01_01219 is the β-carotene ketolase, which belongs to the same protein family.

## Supplementary Tables and Data

**Supplementary Table 1.** Sampling sites, collection dates, physicochemical parameters, downstream analyses and accession numbers of the sequencing reads for the four alpine red snow blooms included in this study, and for the bloom sampled in 2021 that was used for short-read DNA sequencing. Coordinates are given as decimal degrees (WGS84). Values are means ± standard deviation (n = 3). — indicates parameters not measured.

**Supplementary Table 2.** Statistics of the metagenome-assembled genome of Sanguina nivaloides (sheet Metagenome) and of the consensus and large sets of transcripts of the four blooms (sheets Consensus sets and Large sets).

**Supplementary Table 3.** Mapping statistics for the SN_01 transcript dataset onto the bins generated by MetaBAT2 (Kang et al., 2019).

**Supplementary Table 4.** Source and BUSCO (Tegenfeldt et al., 2025) score of the data used for the phylogenomic analysis of *Sanguina nivaloides* within Chlorophyceae. Annotated genomic data refers to data derived from genome annotation, while transcriptomic data is derived from transcriptome assembly. The last two columns identify the datasets of the alignment of 181 genes and give their label in this alignment; datasets that were examined and not retained are indicated.

**Supplementary Table 5.** Model used for each gene in the phylogenomic analysis of *Sanguina nivaloides* within Chlorophyceae. The best models identified by ModelFinder (Kalyaanamoorthy et al., 2017) were used for each gene to generate both the concatenated tree and the gene trees. The 181 alignment files are available in the Zenodo repository.

**Supplementary Table 6.** Concordance factor statistics for the partitioned concatenated phylogeny. ID: Branch ID; gCF: Gene concordance factor (=gCF_N/gN %); gCF_N: Number of trees concordant with the branch; gDF1: Gene discordance factor for NNI-1 branch (=gDF1_N/gN %); gDF1_N: Number of trees concordant with NNI-1 branch; gDF2: Gene discordance factor for NNI-2 branch (=gDF2_N/gN %); gDF2_N: Number of trees concordant with NNI-2 branch; gDFP: Gene discordance factor due to polyphyly (=gDFP_N/gN %); gDFP_N: Number of trees decisive but discordant due to polyphyly; gN: Number of trees decisive for the branch; sCF: Site concordance factor averaged over 100 quartets (=sCF_N/sN %); sCF_N: sCF in absolute number of sites; sDF1: Site discordance factor for alternative quartet 1 (=sDF1_N/sN %); sDF1_N: sDF1 in absolute number of sites; sDF2: Site discordance factor for alternative quartet 2 (=sDF2_N/sN %); sDF2_N: sDF2 in absolute number of sites; sN: Number of informative sites averaged over 100 quartets; Label: Existing branch label; Length: Branch length. An sCF value close to 33% indicates that the three possible topologies around a branch are supported by similar numbers of sites.

**Supplementary Table 7.** Fossils used to calibrate nodes in the Archaeplastida tree. The last column indicates the 12 calibrations applied in the Bayesian dating; the 14 calibrations were applied in the LSD2 control.

**Supplementary Table 8.** Ages of the nodes of the time-calibrated phylogeny. Sheet ‘Main nodes’: mean ages and 95% intervals of nine main nodes under the five clock models (means of the two chains), and in the control with LSD2. Sheet ‘Node ages’: ages of the 147 nodes under the five clock models (PhyloBayes, 16 genes); each model was run twice, and ages are given in million years (Ma). The two chains of the log-normal model have not converged for the age of the root (Supplementary Table 9), and the ages obtained with this model are given for information. Sheet ‘Control LSD2 181 genes’: control with LSD2 on the maximum-likelihood tree of the 181 genes, under a strict clock, with 95% intervals. Sheet ‘LSD2 calibrations’: nodes that carry the fossil calibrations in this control, and bounds applied. Sheet ‘LSD2 calibration removal’: ages obtained in this control when one calibration is removed. Sheet ‘Root-to-tip distances’: distances from the crown node of the Chlamydomonadales to the tips of the tree of the 181 genes. A legend sheet describes each sheet.

**Supplementary Table 9.** Sensitivity of node ages to the clock model, calculated from Supplementary Table 8: comparison of the two chains of each model, comparison of the models two by two, and range of ages over the five models, and over four models when the log-normal model is excluded. The last sheet gives the convergence diagnostics of the two chains of each model (tracecomp): effective sample size and relative difference between chains for each parameter. The two chains of the log-normal model have not converged for the age of the root; the ages obtained with this model are given for information.

**Supplementary Table 10.** Description of the data used for the comparison of amino acid composition and genomic characteristics. The abbreviations listed in column 2 of this table are the same as those used in Supplementary Figs. 6, 7, and 8.

**Supplementary Table 11.** Amino acid frequencies (log₁₀) in the complete protein sets (Sheet 1) and in the proteins that are reciprocal best hits of the *S. nivaloides* reference set (Sheet 2). Frequencies are expressed relative to the mean log₁₀ frequency of the mesophilic algae, and were calculated with a custom script available on GitHub: https://github.com/Alpalga/Metagenome_and_metatranscriptome_S_nivaloides.

**Supplementary Table 12.** Amino acid composition and GC content of coding sequences. Differences of mean frequencies between *Sanguina*, psychrotolerant and mesophilic species; GC content of the coding sequences of 16 assemblies and of the *S. nivaloides* reference set; regression of amino acid frequencies on coding GC content, with the values observed and expected in the three *Sanguina* datasets and in each of the 14 other species.

**Supplementary Table 13.** Genes of the reference set discussed in the article, with the section in which they are discussed, their category and their best hit description in Supplementary Data 1. A second sheet gives, for each step of central carbon metabolism, the candidate of the reference set, its best match in the *A. thaliana* proteome and the result of the reciprocal search.

**Supplementary Table 14.** Prediction of subcellular localisation. Calibration: predictions of DeepLoc 2.1 and of TargetP 2.0 for 16 proteins of the reference set of *S. nivaloides* with an expected compartment (ten plastid proteins and six proteins of the endomembrane system or of the cytosol), and for the β-carotene ketolase SN_01_01219. Other proteins: predictions of DeepLoc 2.1 for the 27 proteins whose location is given in the text or in Fig. 3b. Probabilities are given for each compartment.

**Supplementary Data 1.** Functional categories of *S. nivaloides* genes expressed in red snow. A sheet holding the 5,003 red snow transcripts of the reference set with their similarity results, their GO terms and their sequences, a summary sheet, twenty-one category sheets holding 1,664 entries, each with the basis of its assignment, a sheet giving the evidence for three proteins of lipid droplets identified by sequence search, and a legend sheet defining every column and every qualifier.

**Supplementary Data 1.** Functional categories of *S. nivaloides* genes expressed in red snow. A sheet holding the 5,003 red snow transcripts of the reference set with their similarity results, their GO terms and their sequences, a summary sheet, twenty-one category sheets holding 1,664 entries, each with the basis of its assignment, a sheet giving the evidence for three proteins of lipid droplets identified by sequence search, and a legend sheet defining every column and every qualifier.

**Supplementary Data 2.** Acyl-lipid metabolism genes expressed by *S. nivaloides* in red snow. Two hundred and seventy-four reactions of the acyl-lipid framework, with the candidate of S. nivaloides and of each S. aurantia assembly, the evidence supporting each assignment, and the origin of each step.

**Supplementary Data 3.** Phylogeny of three lipid gene families: full-length sequences, regions used, alignments before and after trimming, reciprocal searches of the family members, and maximum-likelihood trees of the membrane-bound fatty acid desaturases, the patatin-domain lipases and the type 2 phosphatidate phosphatases (Supplementary Figs. 18–20).

**Supplementary Data 4.** Search for ice-binding proteins. Calibration of the search for the DUF3494 family: results obtained with the Pfam model PF11999, the eleven characterised proteins used as queries, a second profile built from them, twelve diatom ice-binding proteins used as an independent positive control, and the number of matches in the reference set, in the two *S. aurantia* proteomes and in five control proteomes. Search for the other structural classes: the 968 reference proteins and their 112 families, the profile of the TXT-repeat type, and the best match of each family in the reference set, in the two *S. aurantia* proteomes and in two control proteomes.

## Supplementary Notes

### Supplementary Note 1. Phylogenomic placement and dating of the lineages that include snow algae

Sister group of the *Sphaerocystis*–*Sanguina* clade. The sister group of the *Sphaerocystis*–*Sanguina* clade is less certain, since it depends on the method. In the two concatenated trees, it is the clade that includes *Heterochlamydomonas inaequalis*, *Chlamydomonas reinhardtii* and the Volvocaceae, with a low support (bootstrap values of 56 and 55; Fig. 1; Supplementary Fig. 13). In the coalescent tree, it is the pair formed by *Oogamochlamys gigantea* and *Lobochlamys segnis* (Supplementary Fig. 12), as in phylogenies based on the 18S rRNA gene. The other close relatives of *Sanguina* identified with the 18S rRNA gene and the *rbcL* marker have no genome data (Procházková et al., 2019).

Position of the snow-associated *Chloromonas* species and support of internal nodes. In the two concatenated trees, the snow-associated *Chloromonas* species are the closest snow algae to the *Sphaerocystis*–*Sanguina* clade, with a low support (bootstrap values of 47 and 41), whereas they branch at a deeper node in the coalescent tree (Supplementary Fig. 12). Some internal nodes of this part of the tree have a low support, with gene concordance factors of 0–8% (percentage of the gene trees that contain the branch) and site concordance factors close to 33%, a value indicating that the three possible topologies around a branch are supported by similar numbers of sites. These nodes are associated with short internal branches (0.008 to 0.027 substitutions per site; Supplementary Table 6).

Sensitivity of node ages to the clock model. For each node, the difference between the highest and the lowest of the mean ages obtained with the five models was divided by the median of these five ages: the median of this ratio over the 147 nodes is 66%; it is 43% for the nodes older than 500 million years (Ma) and 99% for the younger nodes (Supplementary Table 9). When the log-normal model, whose two chains have not converged for the age of the root, is excluded, these three values are 39%, 27% and 51%.

Control with the 181 genes. The choice of the Cox–Ingersoll–Ross (CIR) model is coherent with a control based on the 181 genes, in which the maximum-likelihood tree was dated with a least-squares method under a strict clock, with the 12 calibrations and two additional ones (Supplementary Tables 7 and 8). The CIR model is the only one whose ages are within the 95% intervals of this control for the nine main nodes of Supplementary Table 8, and the removal of any single calibration changes these ages by less than 6%. Since the control shares sequence data and calibrations with the Bayesian analysis, it is a test of coherence and not an independent confirmation. On the same tree, the distance of *Sanguina* to the node of the last common ancestor of the Chlamydomonadales is not larger than that of the other species; its substitution rate does not appear therefore to be higher.

Dates of the four divergences under the five models. The four divergences are placed between 686 and 547 Ma under the CIR model, in the Cryogenian and the Ediacaran, and between 639 and 563 Ma with the control based on the 181 genes. With the other models, the earliest dates are obtained with the log-normal model (792–648 Ma, in the Tonian and the Cryogenian), and the most recent ones with the uncorrelated gamma model (516–382 Ma, from the Cambrian to the Devonian). The divergence of *Sanguina* from *Sphaerocystis*, dated at 428 Ma under the CIR model, is dated between 288 and 635 Ma with the other models (Supplementary Table 8).

### Supplementary Note 2. Amino acid composition and GC content of coding sequences

In the homologous set, *Sanguina* differs from mesophilic species for ten residues (Supplementary Fig. 14b): histidine, serine, glutamine, threonine and methionine are 9 to 28% more frequent, whereas glycine, arginine, tyrosine, glutamate and tryptophan are 5 to 18% less frequent. Alanine is 13% less frequent, but this difference is not significant. Seventeen of the 20 residues vary in the same direction in the two protein sets (Supplementary Table 12). These differences cannot be attributed directly to temperature, since the nucleotide composition of a genome influences the amino acid composition of its proteins (Singer and Hickey, 2000). In the 17 datasets for which coding sequences are available, the content of coding sequences in guanine and cytosine (GC content) ranges from 56 to 72%, and it is correlated with the first axis of variation of amino acid composition, which represents 62% of the variance (r = 0.93; Supplementary Fig. 15). *S. nivaloides* has the lowest value (56%), below that of *S. aurantia* (65 and 66%). This difference is also observed in the distribution of GC content at the third codon position (Supplementary Fig. 6) and when the comparison is restricted to homologous genes (see Methods). The lower frequency of alanine in *Sanguina*, and a part of that of glycine, are explained by this effect.

Once GC content is taken into account, the three *Sanguina* datasets keep a distinct composition. They share an excess of serine and threonine (9 to 22%) and a deficit of glutamate, tyrosine and tryptophan (6 to 14%). The excess of histidine and glutamine is high in the two *S. aurantia* isolates (17 to 26%) and lower in *S. nivaloides* (2 to 9%). However, this composition is not shared by *Chlamydomonas priscuii*, a psychrophilic alga from Antarctica, in which none of these seven residues departs from the value expected from GC content. Conversely, the excess of histidine and glutamine is also found in *Dunaliella salina*, a species that is not associated with cold habitats.

### Supplementary Note 3. Details of the genes expressed in cysts

Flagellar genes and light sensing. Although cysts are immotile, twenty-three transcripts are assigned to flagella and motility, including dynein chains, intraflagellar transport proteins and a reduced centriolar module. The flagellar proteome of *C. reinhardtii* contains several hundred proteins, many of which have no demonstrated role in motility (Pazour et al., 2005). Green motile cells with two flagella were reported in a cultured strain of *S. nivaloides* (Détain et al., 2025). In cysts, the detection of these transcripts does not indicate that a flagellum is assembled, and the underrepresentation of the Gene Ontology (GO) terms related to cilia and motility is coherent with the immotile phenotype. Finally, two proteins with a LOV domain, the domain that senses light in the phototropin blue-light receptors (Christie, 2007), are expressed, which indicates that light sensing is retained.

Enzymes that remove reactive oxygen species (ROS). Cysts express enzymes that remove ROS: three superoxide dismutases, five glutathione peroxidases, four class I heme peroxidases, two glutathione reductases and one catalase. The predicted locations of these enzymes cover the plastid, the mitochondrion, the cytosol, the endoplasmic reticulum (ER) and Golgi, the peroxisome and the extracellular space (Fig. 3b; Supplementary Table 14), whereas the location of the catalase is not resolved. A fifth protein of the class I family, SN_01_01546, is related to TL29, a protein of the thylakoid lumen that has no peroxidase activity in *Arabidopsis thaliana* (Granlund et al., 2009), and it was not counted. A γ-glutamylcysteine synthetase, SN_01_00627, which catalyses the first step of glutathione synthesis, is also expressed (Supplementary Data 1).

Starch turnover and central carbon metabolism. The enzymes of starch degradation are expressed: the two glucan water dikinases and the phosphoglucan phosphatase, which act on the surface of the granule (Ritte et al., 2002; Kötting et al., 2005; Meekins et al., 2013), α-amylases and β-amylases, a plastidial starch phosphorylase and the debranching enzyme ISA3 (Delatte et al., 2006; Edner et al., 2007). A branching enzyme and four transcripts of starch synthesis are expressed at the same time. We detected no homologue of MEX1, the transporter that exports maltose from the chloroplast in *A. thaliana* (Niittylä et al., 2004), whereas a glucose transporter predicted in the plastid and a cytosolic 4-α-glucanotransferase are candidates for the transfer of carbon out of the plastid. Central carbon metabolism is also represented (Supplementary Table 13): reciprocal searches with *A. thaliana* proteins recover ten of the eleven nuclear-encoded enzymes of the Calvin–Benson cycle, the enzymes of glycolysis from glucose-6-phosphate isomerase to pyruvate kinase, the eight steps of the tricarboxylic acid cycle and the seven enzymes of the oxidative pentose phosphate pathway. Triose-phosphate isomerase is the only step of these pathways that is not detected, and no enzyme specific to the glyoxylate cycle was found.

Fatty acid synthesis and catabolism. For fatty acid synthesis, the four subunits of the plastidial acetyl-CoA carboxylase, the malonyl-CoA:acyl carrier protein (ACP) malonyltransferase, a ketoacyl-ACP synthase of the KAS I type and the two reductases of the fatty acid synthase are detected, whereas ACP, the ketoacyl-ACP synthases of the KAS II and KAS III types, the hydroxyacyl-ACP dehydratase and the acyl-ACP thioesterases are not. Triacylglycerol (TAG) was proposed as a source of fatty acids for β-oxidation, although mature droplets are not in contact with mitochondria (Ezzedine et al., 2023). Three enzymes of fatty acid catabolism carry peroxisomal targeting signals. A catabolism located in peroxisomes would be coherent with these observations, and this route remains to be established.

Transport and assimilation of nutrients. Seven transcripts are assigned to phosphate transport, 14 to the uptake and assimilation of nitrogen, an organisation coherent with the nitrate-assimilation system of *C. reinhardtii* (Fernandez and Galvan, 2007), and 24 to the assimilation of sulfur.

Routes to phospholipids. Several routes to phospholipids are not detected. Three enzymes of the synthesis of phosphatidylglycerol (PG) are expressed, but none is predicted in the plastid, and no plastid-predicted phosphatidylglycerophosphate synthase was detected, although *S. aurantia* carries two genes for this enzyme. A plastidial route to PG may nevertheless exist without being detected here, since a second phosphatidate phosphatase, SN_01_03422, groups with the plastidial phosphatidate phosphatases LPPε of *A. thaliana* (Nakamura et al., 2007; Supplementary Fig. 19). None of the three steps of the Kennedy pathway, which leads from ethanolamine to phosphatidylethanolamine (PE), is supported, whereas two of the corresponding genes are present in both *S. aurantia* assemblies, and no route to phosphatidylcholine (PC) is supported either (Supplementary Data 2). The origin of the phospholipids that remain in cyst membranes remains an open question.

Esterification of astaxanthin and fibrillins. For the esterification of astaxanthin, the type 1 diacylglycerol acyltransferase (DGAT) of *Haematococcus lacustris* acylates xanthophylls in the ER (Ma et al., 2022); among the three DGAT expressed in cysts, SN_01_00671 is of type 1 and is therefore a candidate. Two other acyltransferases expressed in cysts, SN_01_01083 and SN_01_01721, are also candidates. They belong to the esterase/lipase/thioesterase family, which includes the phytyl ester synthases of the chloroplast of *A. thaliana* (Lippold et al., 2012) and the enzymes that esterify xanthophylls in the flowers of tomato and other plants (Ariizumi et al., 2014; Kishimoto et al., 2020); their location and their substrates are not known. Within the plastid, nine fibrillins are expressed, which contribute to carotenoid–lipid structures but do not cross the envelope (Deruère et al., 1994; Singh and McNellis, 2011). Five enzymes of the carotenoid cleavage dioxygenase family, which degrade carotenoids, are also expressed (Supplementary Data 1).

Fatty acid desaturases. Several classes of desaturases are expressed in cysts (Supplementary Fig. 20), with a plastid acyl-ACP desaturase, an ω6 desaturase of the FAD2 type, the single chlorophycean plastid ω3 desaturase (Li-Beisson et al., 2015) and a desaturase of the FAD5 type, whereas the plastid ω6 desaturase FAD6, which is encoded in both *S. aurantia* assemblies, is not detected. Three additional desaturases carry an N-terminal cytochrome *b*_5_ domain. SN_01_02190 groups with the Δ4 desaturase of *C. reinhardtii* (Zäuner et al., 2012), and SN_01_04580 with the sphingolipid Δ8 desaturases of *A. thaliana*, which contribute to the performance of this plant at low temperature (Chen et al., 2012), whereas no transcript can be assigned to the Δ5 desaturase (Kajikawa et al., 2006).

Search for ice-binding proteins. In a calibrated search, the Pfam model of the DUF3494 domain, PF11999, recovers eleven characterised algal ice-binding proteins and twelve diatom ice-binding proteins, and returns no match in five control proteomes; it returns no match in the reference set of *S. nivaloides* or in either *S. aurantia* assembly (Supplementary Data 4). The search was then extended to the other known classes, with 968 proteins recorded as antifreeze, ice-binding or ice-nucleation proteins in algae, plants, fungi, bacteria, archaea and animals, which form 112 families. None of them identified an ice-binding protein in the reference set or in *S. aurantia*: the proteins of the TXT-repeat type had no match, and the only matches concerned sequences of low complexity or general protein families, such as proteins with leucine-rich repeats and chitinases, which had higher scores in *A. thaliana* (Supplementary Data 4).

